# Minimally mutated high-affinity TCRs yield potent and specific T cell engagers

**DOI:** 10.64898/2026.12.15.774306

**Authors:** Mrunal Sakharkar, Saira P. Reyes, Vivien Qiao, Amanda Chan, Emme Pogue, Kathryn C. Breuckman, Patrick V. Holec, Sophie Wazlowski, Elizabeth McGurk, Irina Burnina, Cameron Henkel, Asparouh Lilov, Morgan Morrill, Karen Stemm, Nicole Amagliani, Adam Gearhart, Beth Sharkey, Todd Boland, Elizabeth Parker, Michael Brown, Cory L. Ahonen, James C. Geoghegan, Arvind Sivasubramanian, Eric Krauland, Michael E. Birnbaum, C. Garrett Rappazzo

## Abstract

Soluble T cell receptors (TCRs) target otherwise-inaccessible intracellular antigens via pMHC (peptide-major histocompatibility complex) recognition and generate potent and specific therapeutics when reformatted into bispecific T cell engagers (TCEs). Potency in clinically validated TCE formats requires extensive affinity maturation of natively low-affinity TCRs, which has been linked to loss of peptide specificity and to off-target reactivity. However, it remains unclear whether this reduced specificity is intrinsic to high-affinity soluble TCRs, or if it is instead attributable to discrete mutations introduced during maturation. Here, we used a yeast-based platform to generate high-affinity variants of the tumor-targeting 1G4 TCR, achieving ∼100,000-fold improved affinities with as few as six mutations, comparing favorably to previously derived high-affinity variants. Using deep mutational scanning, we mapped the primary drivers of enhanced TCR affinity to positions outside the peptide-contacting interface. This enabled our minimally mutated high-affinity TCR variants to preferentially retain favorable peptide specificities relative to a more heavily mutated affinity-matched benchmark while maintaining equivalent potencies in a clinically validated TCE format. This work provides key insights into optimal approaches for generating high-affinity soluble TCRs and the development of safe and effective pMHC-targeting therapeutics.

## Introduction

The pMHC pathway provides a unique window into the intracellular proteome of host cells, enabling T cell immunosurveillance of antigenic peptides derived from otherwise-inaccessible nuclear and cytosolic proteins via T cell receptor (TCR) recognition. Also known as pHLA (peptide-human leukocyte antigen) complexes in humans, this recognition pathway is crucial to the immune response to pathogen infection and cancer, and is frequently targeted by anti-viral and anti-tumor therapies designed to eradicate diseased cells while sparing neighboring healthy cells ^1^. Among pMHC-targeting therapeutic modalities, T cell engagers (TCEs) represent a promising class of protein biologics, best exemplified by the approval of tebentafusp for the treatment of uveal melanoma in HLA-A2-positive patients in 2022 ^2^. These TCEs co-opt a patient’s immune response by physically linking a T cell engaging domain to a pMHC-targeting domain – such as an anti-CD3 antibody and an anti-HLA-A2 GP100_280-288_ TCR, respectively – to redirect T cell cytotoxicity against target-expressing cells. Importantly, unlike related cell therapy approaches, pMHC-targeting TCEs can be used off-the-shelf without the need for lymphodepletion or T cell isolation, expansion, and reinfusion, thus improving the speed and ease of patient access and driving continued clinical interest ^1, 3^.

However, while cell therapies can utilize natively low-affinity (1-100 µM) TCRs to drive cytotoxic responses against pMHC targets with low target densities (10s-100s copies per cell) through sensitive cell-signaling pathways, the physical linkage-dependent activity of TCEs necessitates supra-physiological pMHC affinities (< 1 nM) for efficacy in clinically validated formats ^4, 5^. This requirement for high affinity complicates the development of pMHC-targeting TCEs, as it requires either the affinity maturation and solubilization of natively low-affinity and membrane-bound TCRs, or the discovery and engineering of novel high-affinity binders, such as TCR-mimetic (TCRm) antibodies or synthetic minibinders ^6, 7^. Furthermore, high pMHC affinities have been linked to increased cross-reactivity against unrelated peptides, posing increased risks for off-target toxicity ^8, 9^. In the most extreme case, a cell therapy bearing an affinity-matured HLA-A1 MAGE-A3-targeting TCR caused fatal cardiotoxicity due to cross-reactivity with a structurally similar peptide derived from the cardiomyocyte protein titin ^10, 11, 12^. Therefore, the development of safe and effective pMHC-targeting TCEs requires binders that balance these requirements for both high affinity and high specificity.

Among pMHC-binding modalities, soluble TCRs uniquely benefit from the intrinsic specificity of TCR-pMHC recognition, with thymic selection pruning self-reactive TCRs from natural repertoires ^13, 14^. Consistent with this ingrained specificity, soluble TCRs have previously exhibited superior peptide recognition profiles relative to affinity- and target-matched TCRm antibodies in head-to-head comparisons ^13^, although more recently discovered TCRm antibodies and minibinders designed with a greater emphasis on specificity also display favorable recognition profiles ^15, 16^. However, the generation of high-affinity soluble TCRs is complicated by their natively low affinities and membrane-bound expression, requiring substantial engineering of the wild-type TCR. This engineering has been achieved primarily via expression in phage, yeast, or mammalian-based display platforms, which are used to generate stably expressed TCR variants with high affinities via sequential cycles of diversification and enrichment ^17, 18, 19^. Additionally, these high-affinity TCR variants are often highly mutated, including at germline-encoded and peptide-contacting positions ^5, 20^, subverting natural thymic safeguards and potentially weakening their intrinsic specificities by providing opportunities for altered recognition ^8^. However, limiting mutational load is rarely a design parameter for TCR affinity maturation, despite the risks for altered peptide recognition ^5^ or increased immunogenicity ^21^.

This relationship between TCR affinity, mutational load, and specificity is exemplified by affinity-matured variants of 1G4 TCR, a patient-derived clone specific to the tumor-restricted antigen HLA-A2 NY-ESO-1/LAGE-1_157–165_ ^22^. This TCR was previously affinity matured in phage via diversification of its pMHC-contacting alpha- and beta-chain CDR (complementarity determining region) loops, yielding variants with very high affinities (up to 26 pM) but also high mutational loads, with up to 14 mutations relative to parent ^9, 18^. Bispecific TCEs generated with the highest affinity and most heavily mutated variant, 1G4 α_58_β_61_ (also known as c58c61, c113, and TCR-NYE_0.048nM_) elicited potent T cell cytotoxicity against numerous NY-ESO-1 / LAGE-1-positive tumor cell lines in co-culture assays and protected against tumor challenge in a mouse xenograft model ^4, 23^. However, this heavily mutated high-affinity variant also displayed reduced specificity relative to its less mutated, lower-affinity peers derived from the same lineage across multiple assays, linking increased affinity with reduced specificity ^13^. It remains unresolved whether this reduced specificity was inherent to its higher affinity or instead attributable to discrete mutations accrued during maturation – including at peptide-contacting sites ^24^ – and the impact of this reduced specificity on cross-reactivity to human off targets has not been thoroughly investigated.

Here, we generated high-affinity variants of 1G4 TCR to determine if high mutational loads are necessary to generate potent soluble TCR-based TCEs, and to determine if less mutated high-affinity variants exhibit improved peptide specificities. Through iterative cycles of affinity maturation with a minimal-mutation strategy in a yeast-based platform, we generated 1G4 TCR variants with ∼100,000-fold improved affinities with as few as six mutations, comparing favorably with the heavily mutated high-affinity benchmark, 1G4 α_58_β_61_. Building upon these results, we used a deep mutational scanning (DMS) approach to map the primary drivers of 1G4 TCR affinity maturation to a small set of non-peptide-contacting sites, including at positions outside the pMHC interface, enabling our minimally mutated variants to retain largely unaltered peptide-contacting interfaces. By contrast, many of the mutations in 1G4 α_58_β_61_, including at sites within its peptide-contacting interface, were unnecessary or even detrimental to its high affinity. Consistent with these findings, 1G4 α_58_β_61_ exhibited altered specificity at peptide positions neighboring its interface mutations and displayed weakened specificity relative to our minimally mutated variants, binding to a greater number of human off targets and binding stronger to a shared off target in a manner attributable to its excess mutations. Lastly, we found that our minimally mutated TCR variants were equipotent to 1G4 α_58_β_61_ when reformatted into a clinically validated TCE format, suggesting that affinity and potency may be separable from specificity for soluble TCR-based TCEs and providing key insights into optimal strategies for generating potent and specific pMHC-targeting therapeutics.

## Results

### Yeast libraries yield minimally mutated high-affinity TCR variants

To generate minimally mutated high-affinity variants of 1G4 TCR, we adapted a previously reported yeast-based antibody affinity maturation platform^25^ for TCR expression, incorporating disulfide-stabilized constant regions^26^ in a bivalent, antibody-like, TCR-Fc format that has shown high expression in a mammalian display platform ^19^. 1G4 TCR-Fc was subjected to iterative cycles of diversification and selection with recombinant HLA-A2 NY-ESO-1_157–165_ C9V (SLLMWITQV) – a heteroclitic target peptide containing a Cys to Val mutation at MHC-anchor position 9 to improve pMHC stability while preserving TCR recognition ^27^ – to generate affinity-matured variants (**Figure 1A, Supplementary Figure 1A**).

**Figure 1.**
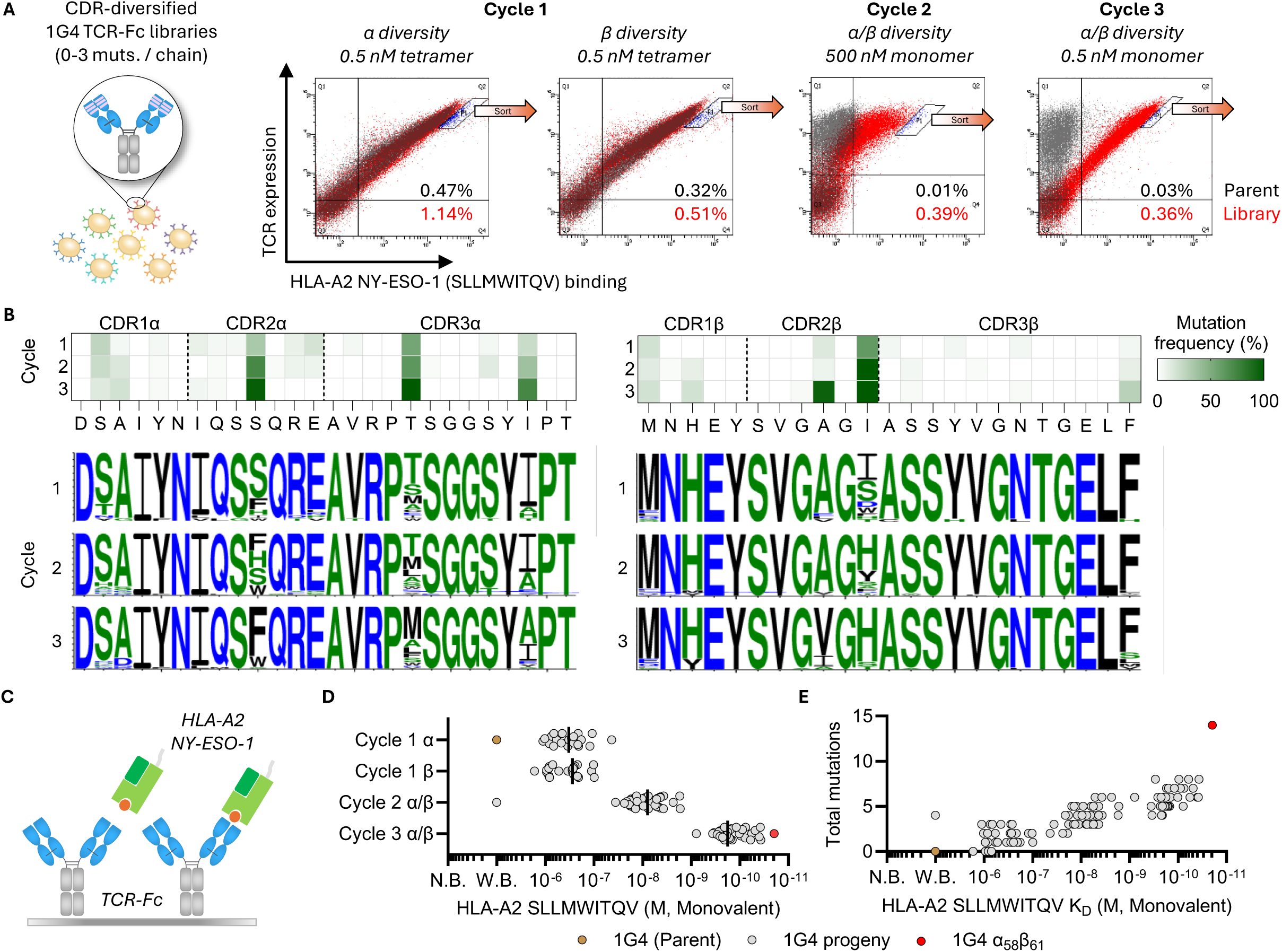
Generating minimally mutated high-affinity 1G4 TCR variants. A) Schematic overview of 1G4 TCR-Fc affinity maturation in a yeast-based platform, enriching a high-affinity population of CDR-diversified variants (red) over three sequential cycles of diversification and selection. Flow cytometry plots for parental 1G4 TCR overlaid in black for comparison. Percentages indicate the fraction of events within gated populations. B) Mutation frequencies at each alpha- or beta-chain CDR position in the terminal selection outputs of each affinity maturation cycle, with associated sequence logos indicating percent composition of each amino acid. C) Schematic overview of monovalent kinetics assays with TCR-Fc immobilized on the sensor chip and pMHC monomer in solution. D-E) Monovalent affinities of unique library-derived 1G4 TCR-Fc variants, as determined by Carterra kinetics, grouped by maturation cycle (D) or plotted relative to their total amino acid mutations (E). High-affinity control 1G4 α_58_β_61_ and parental 1G4 TCR shown for comparison. Bars represent medians. N.B., Non-binder under assay conditions; W.B., Weak binder under assay conditions, unable to assign K_D_.

In cycle 1 of affinity maturation, each complementarity determining region (CDRs 1-3) of the alpha or beta chain was simultaneously diversified to encode up to a single amino acid mutation per CDR (up to 3 mutations per chain), minimizing mutational burden and enabling deep sampling of beneficial mutation combinations within each chain. Following two rounds of FACS (fluorescence-activated cell sorting)-based selections with tetramerized pMHC, the alpha- or beta-diversified variants that displayed improved binding over parental 1G4 TCR were isolated, and their diversified chains were extracted and recombined into a single cycle 2 library (**Figure 1A, Supplementary Figure 1A**). This combinatorial library encoding diversity in all 6 alpha and beta CDRs was selected with monomeric pMHC antigen, enriching TCR variants that incorporated cooperative mutations across both chains. The cycle 2 TCR variants with the most improved binding were isolated after two rounds of FACS-based selections and their diversified chains were then used as templates for a CDR-shuffle reaction ^28^. This reaction extracted the diversified CDRs of enriched variants to generate a combinatorial cycle 3 library that sampled reshuffled combinations of enriched CDRs across both chains, further improving sampling depth. This library was subjected to increasingly stringent pMHC monomer-based selections, yielding a final population of high-affinity TCR variants (**Figure 1A, Supplementary Figure 1A**). Importantly, these high-affinity variants did not display binding to high concentrations of an HLA-matched off-target (HLA-A2 ELAGIGILTV) tetramer, indicating that they retained peptide-dependency for their binding (**Supplementary Figure 1B**).

Sequence analysis of the terminal selection outputs from each cycle of affinity maturation revealed convergent CDR mutations, primarily concentrated on five positions across both chains: S59αF/W in CDR2α, T109αA/L/M and I115αA in CDR3α, A63βI/V and I65βH in CDR2β (IMGT numbering) (**Figure 1B**). Interestingly, double mutants were frequently observed in CDR3α and CDR2β despite their 0-1 mutation per CDR design, suggesting that rare synthesis errors, amplification errors, or recombination events enabled these combinations to form and enrich over sequential cycles. In addition, A63βV and I65βH in CDR2β appeared to have an interdependent relationship, with A63β remaining largely unaltered in early rounds and I65βS/D/W enriched in cycle 1, but A63βV and I65βH dominating by cycle 3.

Monovalent surface plasmon resonance (SPR)-based binding kinetics of unique library-derived variants from each cycle revealed progressive improvements in their equilibrium dissociation constants (K_D_), with cycle 1 variants reaching double-digit nanomolar binding affinities, cycle 2 variants reaching single-digit nanomolar binding affinities, and all cycle 3 variants achieving picomolar binding affinities (**Figures 1C, 1D**). Top cycle 3 variants exhibited affinities up to 36.9 pM, comparable to the previously derived high-affinity benchmark, 1G4 α_58_β_61_ (K_D_ = 19.6 pM) ^18^, and approximately 100,000-fold improved over parental 1G4, which showed weak binding under the assay conditions of our experiment, but has previously been characterized to bind HLA-A2 SLLMWITQV with a K_D_ of 5-7 µM ^29, 30^ (**Figure 1D, Supplementary Table 1**). In addition, our top variants reached parity with 1G4 α_58_β_61_ in their dissociation rate constants (k_off_), which are key determinants of potency in TCR-based T cell engager formats (**Supplementary Table 1**) ^31^. Notably, however, our top affinity-matured variants from our selections achieved these high affinities with as few as 6 amino acid substitutions, comparing favorably with the 14 substitutions found in 1G4 α_58_β_61_ (**Figure 1E, Supplementary Table 1)**. Furthermore, 4/5 of the most frequently mutated sites within our high-affinity progeny were shared with 1G4 α_58_β_61_ (S59αW, T109αL, A63βI, and I65βT), suggesting that they adopt a similar mechanism of enhanced affinity, albeit with increased efficiency (**Figure 1B, Supplementary Table 1**).

As the high-affinity benchmark 1G4 α_58_β_61_ contains mutations in non-CDR sites within the HV4 region (a hypervariable loop within framework region 3) ^32^ of each chain (**Supplementary Table 1**), we also conducted a parallel effort to test whether incorporating diversity into these regions would improve upon our CDR1-3 diversified designs. These CDR1-3- and HV4-diversified libraries encoded up to 4 amino acid mutations per chain (one mutation per diversified region) and were similarly constructed and selected. The terminal outputs from cycle 3 of these libraries yielded highly similar mutation frequencies relative to the CDR1-3 diversified libraries, but yielded additional enrichments in select HV4 sites, contributing to a higher mutational load overall (**Supplementary Figures 1C, 1D**). However, the affinities of these outputs did not differ significantly from matched CDR1-3 outputs, reaching a maximum affinity of 48.7 pM, suggesting that CDR1-3 diversification alone is sufficient to drive high affinity for 1G4 TCR (**Supplementary Figure 1E, Supplementary Table 1**).

Additionally, as previous studies have proposed that alterations of peptide contacts may provide an ideal strategy for achieving high affinity and high specificity ^33^, we evaluated a 1G4 affinity maturation library designed with diversity only at its 13 peptide-contacting positions, as defined by analysis of the previously published structure of 1G4 in complex with HLA-A2 SLLMWITQC ^27^ (**Supplementary Figure 2A**). These libraries were designed with 0-1 mutations in CDR1α (1 contact) and 0-2 mutations in CDR3α (6 contacts), or 0-1 mutations in CDR1β (1 contact) and 0-2 mutations in CDR3β (5 contacts), to generate cycle 1 libraries encoding 0-3 contact mutations each. These libraries were iteratively selected and re-diversified as above to enrich for high-affinity variants across two cycles (**Supplementary Figure 2A**). A third maturation cycle was not pursued due to limited sequence diversity.

Sequence analysis of the resulting cycle 2 progeny showed strong sequence convergence on T109αA/M/S within CDR3α, and comparatively weak convergence on Y108βN and N112βG/S in CDR3β (**Supplementary Figure 2B**). These enrichments overlapped with the fully diversified CDR1-3 libraries in the CDR3α, but not in the CDR3β, suggesting that a subset of peptide-contacting mutations may have been outcompeted by – or incompatible with – other highly enriched mutations in the fully diversified libraries. Overall, these variants were less mutated and significantly lower affinity than matched progeny from the fully diversified CDR1-3 libraries, reaching a maximum affinity of 22.3 nM (**Supplementary Figures 2C, 2D**). These results suggest that peptide contacts alone may be insufficient for generating the very high affinities required for potent soluble TCR-based TCEs ^4, 5^.

Collectively, these results demonstrate that iterative selections of minimally mutated CDR-diversified libraries in a yeast-based platform efficiently generate high-affinity TCRs with comparable affinities and substantially fewer mutations than previous approaches. They further suggest that the very high affinities required for soluble TCR-based therapeutics require coordinated maturation of diverse TCR sites.

### Mutations at non-peptide-contacting sites drive 1G4 TCR affinity maturation

While simultaneous CDR1-3 diversification efficiently generated high-affinity variants, it provided only low-resolution information on the individual mutations that drove affinity maturation due to limited sequencing depth, unequal representation of mutations in underlying libraries, and the confounding effects of multiple mutations per clone. Therefore, to better understand how our minimally mutated variants efficiently achieved high affinity, we designed a deep mutational scanning (DMS) experiment to comprehensively map the primary drivers of 1G4 affinity maturation with high resolution at the level of single substitutions. Libraries were redesigned to encode only a single amino acid mutation per construct (5/6 CDRs remain unmutated), pooled by chain, and selected for improved binding over the parental TCR (**Figure 2A**). Pre- and post-selection single-substitution libraries were then deep sequenced to calculate the enrichment ratios for each amino acid substitution relative to the unmutated (parental) construct to determine which individual substitutions drove enhanced affinity (**Figure 2A, Supplementary Figure 3A**).

**Figure 2.**
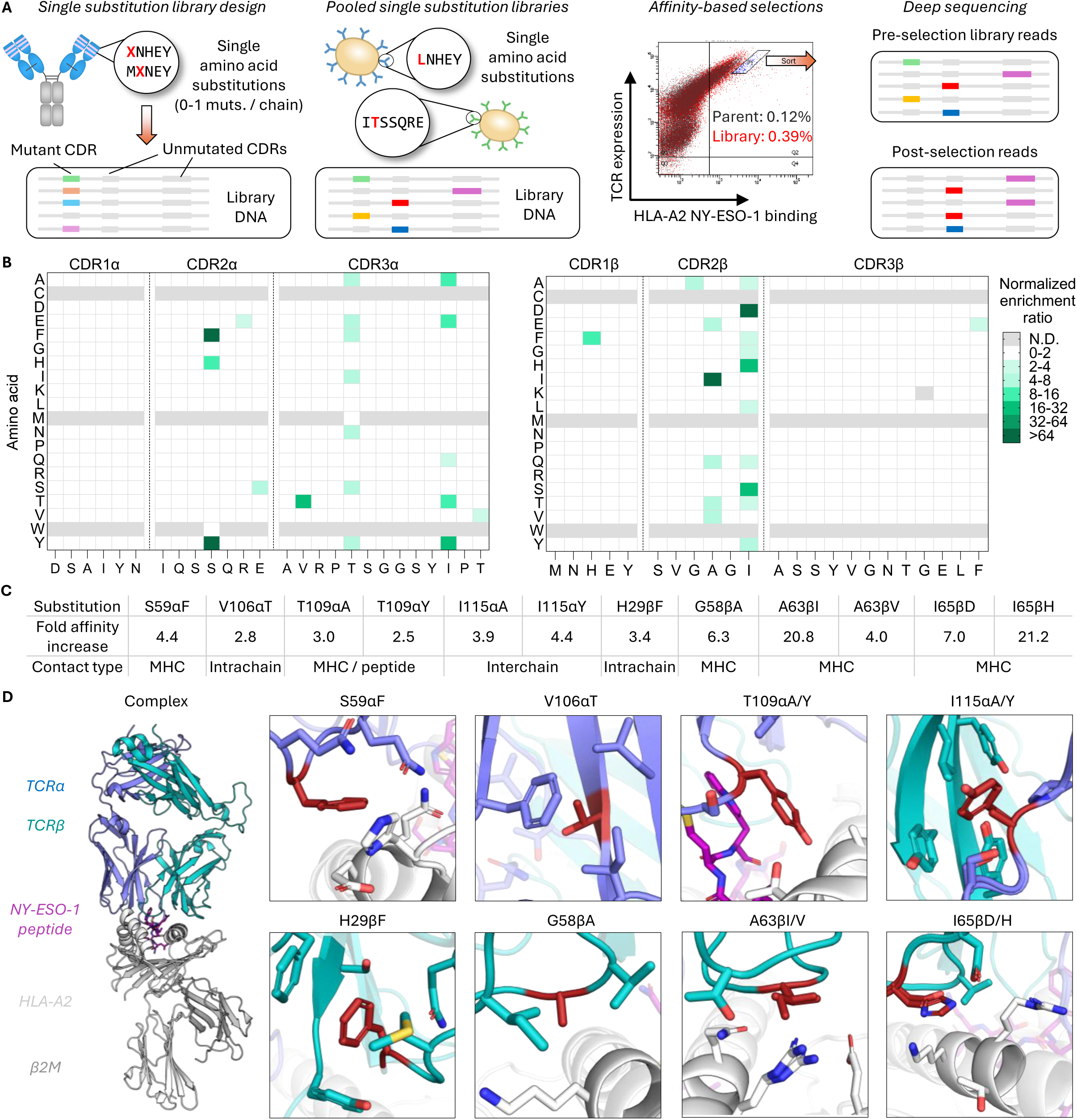
Deep mutational scanning (DMS) of 1G4 TCR affinity enhancements. A) Schematic overview of DMS workflow, with libraries of single substitution TCR variants pooled by chain for FACS-based enrichment of variants with improved affinities over parental TCR, followed by deep sequencing and comparison of pre- and post-selection reads to calculate positional enrichment ratios. B) Heatmap of positional enrichment ratios for single amino acid substitutions in the terminal round of selection, normalized to the unmutated (parental) construct, as determined by deep sequencing. N.D., not determined due to low read count in pre-selection library. C) Effect of top DMS-enriched single substitutions on the apparent affinity of 1G4 TCR, as assessed by Octet kinetics in an avid orientation, and predicted structural contact type of enriched substitutions. D) Computationally-predicted structural models of DMS-enriched affinity-enhancing single substitutions (red), with surrounding residues (colored by chain) shown for context and side-chains colored by elemental composition.

Analysis revealed a sparse but highly enriched set of single substitutions, with 37 substitutions across 12 positions in 5/6 CDRs displaying a normalized enrichment ratio (ER) > 2. Notably, enrichments were primarily concentrated on the same five positions (S59α in CDR2α, T109α and I115α in the CDR3α, and A63β and I65β in CDR2β) that were most frequently mutated in our simultaneous CDR1-3 diversification approach (**Figure 2B**, **Figure 1B**), validating our deep sequencing-based approach. Additional enrichments were also observed at R64α and E65α in CDR2α, V106α and T117α in CDR3α, and H29β, G58β, and F117β in CDRs 1β, 2β, and 3β, respectively. Notably, 5/7 of these additional sites showed little-to-no enrichment in our simultaneous CDR1-3 diversification approach, highlighting the ability of DMS to identify rare sub-dominant mutations.

To further validate that these enriched single substitutions drive cooperative affinity enhancements when combined, we generated a combinatorial affinity maturation library encoding enumerated combinations of all 37 DMS-enriched single substitutions, with up to 3 substitutions per CDR, and conducted iterative selections with pMHC monomer to enrich high-affinity variants (**Supplementary Figure 3B**). Terminal selection outputs from this DMS-guided affinity maturation library exhibited very high affinities, with a top K_D_ of 33.9 pM, and displayed higher affinities overall than the terminal outputs from our iteratively shuffled minimal-mutation libraries (*p* < 0.01) (**Supplementary Table 1**, **Supplementary Figure 3C**). In addition, these DMS-guided variants were significantly more mutated than the high-affinity variants from our initial minimal-mutation libraries (*p* < 0.0001), bearing up to 12 total CDR mutations (**Supplementary Figure 3D**). These results suggested that our DMS-enriched substitution set included many cooperative affinity-enhancing mutations, but also likely included mutations that minimally benefit affinity.

To delineate which DMS-enriched substitutions are the primary drivers of enhanced affinity, we next generated and evaluated a set of 17 single substitution 1G4 TCR variants encoding highly enriched substitutions from each of the 12 enriched CDR positions (**Supplementary Table 2**). To account for the low affinity of the parental 1G4 TCR, each variant was evaluated in an avid orientation, with TCR-Fc binding bivalently to immobilized pMHC antigen (**Supplementary Figure 3E**). Consistent with their high enrichment ratios, substitutions at the five frequently mutated sites in the CDR2α (S59αF), CDR3α (T109αA/Y, I115αA/Y), and CDR2β (A63βI/V, I65βD/H) each improved the apparent equilibrium dissociation constant (K_D,App_) by at least 2-fold, with CDR2β substitutions A63βI and I65βH each increasing affinity 21-fold (**Figure 2C, Supplementary Table 2**). Furthermore, highly enriched substitutions at three additional sites – V106αT in CDR3α, H29βF in CDR1β, and G58βA in CDR2β – also increased affinity by greater than 2-fold. Overall, 12/17 single substitutions across 8 CDR positions enhanced 1G4 affinity, and normalized enrichment ratios were moderately correlated with measured apparent affinities (*R*² = 0.57), supporting their use to map affinity enhancing mutations (**Supplementary Figure 3F)**.

As a final test of our enrichment data, we conducted a DMS-guided reversion of the highly mutated benchmark 1G4 α_58_β_61_, retaining only 5/14 mutations that overlap positionally with our affinity-enhancing substitutions (S59αW, T109αL, G58βA, A63βI, I65βT). Notably, this reverted variant (α_58_β_61,rev_) retained relatively high-affinity, with a monovalent affinity of 274 pM, representing only a 14-fold decrease relative to its parental clone despite containing nine fewer mutations (**Supplementary Table 1**). Reintroduction of a sixth mutation at a neighboring position (S58αP) near-fully restored its affinity (48.4 pM), yielding a minimally mutated high-affinity variant of 1G4 α_58_β_61_ (α_58_β_61_,_min_) (**Supplementary Table 1**). Reverting the remaining 8 mutations, however, had minimal (R86αS, S110αL, S113αT, G64βQ) or even detrimental (T84βI, V109βL) impacts on affinity, suggesting that the high mutation load of 1G4 α_58_β_61_ may be due in part to the presence of passenger mutations, or mutations that compensate for deleterious CDR mutations, as previously suggested by energetic modeling of 1G4 α_58_β_61_ ^34^.

These results suggest that a small set of substitutions at 8 CDR positions are the primary drivers of 1G4 TCR affinity maturation. Therefore, to understand the structural role of these positions, we mapped each of our validated affinity-enhancing substitutions onto the previously solved crystal structure of 1G4 TCR in complex with HLA-A2 SLLMWITQC ^27^. We also modeled the TCR-pMHC complex for each single substitution using TCRmodel2 ^35^ (**Figure 2D**). Among these affinity-enhancing CDR positions, 5/8 were MHC contacts in the parental 1G4 structure (S59α in CDR2α, T109α in CDR3α, and G58β, A63β, and I65β in CDR2β), including the 3 positions associated with the largest affinity improvements (**Figures 2C, 2D**). This suggests that substitutions at these positions optimize the MHC-contacting interface, as previously shown for related 1G4 TCR CDR2 mutations ^34, 36^. The remaining 3 affinity-enhancing positions were located either at intrachain interfaces (V106α in CDR3α and H29β in CDR1β) or the alpha-beta interchain interface (I115α in CDR3α), distal from the pMHC interface (**Figures 2C, 2D**). Substitutions at these positions may increase affinity by stabilizing the fold of the TCR or conformation of its CDR loops ^34, 37^. Notably, MHC-contacting T109α was also predicted to contact the peptide both in the wild-type and modeled single substitution complexes (**Figure 2C, 2D**), albeit through its backbone carbonyl ^27^, limiting the potential impact of its side chain on the peptide interface. In addition, substantial enrichments (normalized ER > 2) were not observed at the remaining 12 peptide-contacting positions (**Figure 2B, Supplementary Figure 2A**), providing mechanistic insights into the limited affinity gains of libraries diversified exclusively at peptide contacts (**Supplementary Figure 2D**).

Together, our results provide a comprehensive map of the substitutions that drive the affinity maturation of 1G4 TCR, with substitutions at 8 CDR positions primarily responsible for enhanced affinity. They also provide an improved understanding of how our minimally mutated 1G4 TCR variants achieved high affinity, with DMS-guided revertants containing as few as 5 substitutions exhibiting picomolar affinities. Most notably, however, they suggest that minimally mutated 1G4 variants may achieve high affinity without major alterations to the peptide-contacting interface, potentially providing an avenue for high-affinity variants to retain highly specific peptide interactions.

### Minimally mutated 1G4 TCR variants better retain peptide specificity

A key concern for affinity-matured TCRs is the potential for increased cross-reactivity with peptides presented by healthy cells, leading to off-target toxicity ^5^. As TCRs recognize antigens through their CDR loops, including via conserved germline-encoded residues in CDRs 1/2, careful examination of peptide cross-reactivity is essential for TCRs containing engineered CDR sequences. Based on a preliminary alanine-scan specificity screen of our top minimally mutated TCR variants (**Supplementary Figure 4A**), we selected two leads, ADI-85747 and ADI-85753, for further evaluation. These variants showed the greatest overall loss of binding to peptide-receptive T2 cells when individual residues of the anchor-modified target peptide (SLLMWITQV) were substituted for alanine. They also possessed high affinity for the target pMHC and contained relatively few mutations (8 or 9 mutations, respectively) compared to 1G4 α_58_β_61_ (**Figure 3A, Supplementary Figure 4A, Supplementary Table 1**).

**Figure 3.**
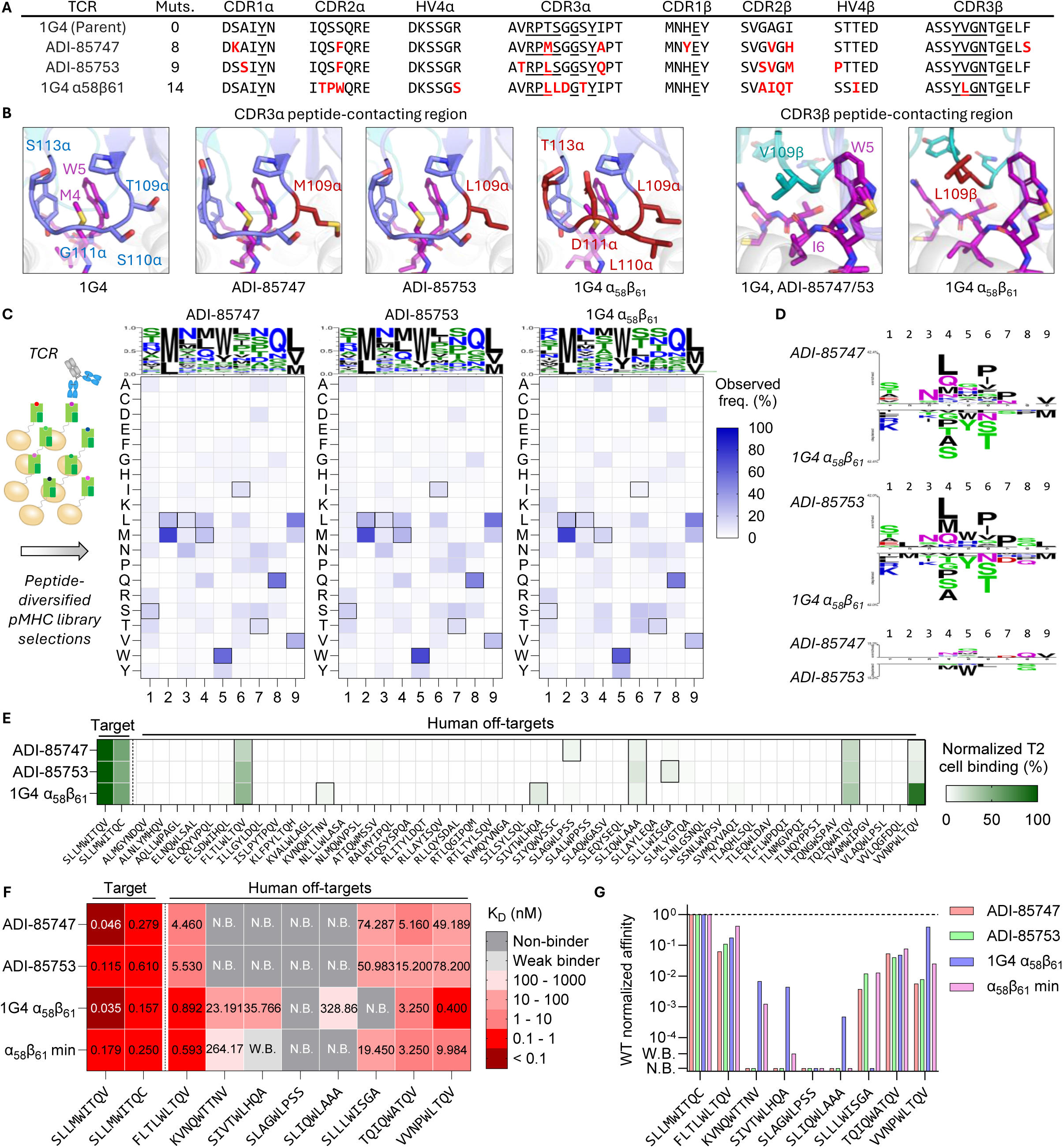
Comparative specificity of high-affinity 1G4 TCR variants. A) Table of high-affinity 1G4 variants, highlighting mutations relative to parent (red) and peptide-contacting residues (underline). B) Peptide-contacting regions from solved or modeled structures of 1G4 TCR variants in complex with HLA-A2 SLLMWITQC, highlighting wild-type (colored by chain) and mutated (red) CDR3 positions and neighboring peptide positions (magenta). C) Overview of pMHC library-based peptide specificity determinations, with TCR-enriched amino acid frequencies at each peptide position from the terminal round of selection, as determined by deep sequencing. Black boxes denote the anchor-modified target peptide (SLLMWITQV). D) Pairwise comparisons of positional amino acid frequencies in the terminal rounds of selection of peptide-diversified libraries, indicating amino acids with statistically significant differences in enrichment (p < 0.001) at a given peptide position, calculated for each pair of high-affinity 1G4 TCR variants. Statistical comparisons performed by two-sided t-tests, with Bonferroni corrections for multiple hypothesis testing. The height of each symbol is proportional to the difference in frequency of the corresponding amino acid at a given position. E) Heatmap of TCR binding to T2 cells loaded with target or predicted human off-target peptides, normalized to anchor-modified target peptide binding. F) Monovalent affinities of high-affinity 1G4 TCR variants to target and off-target pMHC complexes, as determined by SPR-based Biacore kinetics. G) Ratios of measured off-target pMHC complex affinities relative to wild-type target (SLLMWITQC) pMHC complex. N.B., non-binder under assay conditions; W.B., weak binder under assay conditions, unable to determine K_D_.

To evaluate the impact of affinity maturation on peptide specificity, we compared the sequence, structural, and binding properties of ADI-85747, ADI-85753, and 1G4 α_58_β_61_. Comparison of TCRmodel2-predicted complexes of ADI-85747 and ADI-85753 with previously solved crystal structures of 1G4 or 1G4 α_58_β_61_ in complex with HLA-A2 SLLMWITQC ^24, 27, 35^ revealed noteworthy differences in their peptide-contacting interfaces (**Figures 3A, 3B**). 1G4 α_58_β_61_ possessed numerous mutations in the peptide-contacting region formed by CDR3α and CDR3β, including T109αL, S110αL, G111αD, S113αT, and V109βL, with 4/5 of these mutations found to be unnecessary for its high affinity (**Figure 3B, Supplementary Table 1**). By contrast, minimally mutated variants ADI-85747 and ADI-85753 each possessed only a single CDR3α mutation in this region (T109αM/L, respectively) (**Figure 3B, Supplementary Table 1**). In the parental 1G4 TCR complex, T109α, S110α, and G111α each interacted with the target peptide at Met4, and V109β interacted with the peptide at Trp5 and Ile6 ^27^. These interactions were altered in 1G4 α_58_β_61_, with a restructured CDR3α loop conformation surrounding Met4, including loss of a peptide contact at L110α, and an altered contact between L109β and Ile6 (**Figures 3A, 3B**) ^24, 34^. By comparison, structural modeling suggested that ADI-85747 and ADI-85753 retained the native CDR3α and CDR3β loop conformations and peptide contacts of parental 1G4 in these regions (**Figure 3B**). The remaining peptide contacts in CDR1α and CDR1β (Y37α and E37β, respectively) remained unaltered in all variants ^27^ (**Figure 3A)**.

Based on these observations, we theorized that 1G4 α_58_β_61_ would show altered peptide specificity relative to our minimally mutated high-affinity variants, particularly at peptide positions Met4 and Ile6, due to its altered peptide-contacting interface. To test this theory, we first assessed the impact of single alanine substitutions to the anchor-modified target peptide (SLLMWITQV) on the binding of each high-affinity variant in a peptide-loaded alanine-scan kinetics assay (**Supplementary Figure 4B**). Loss of affinity maps the peptide contacts of the TCR, and the magnitude of the affinity loss reflects the importance of that peptide position to the binding interface. Consistent with previous alanine scan assays for 1G4 and 1G4 α_58_β_61_ ^13, 38^, all high-affinity 1G4 TCR variants displayed diminished binding (>5-fold reduced affinity) to alanine-substituted variants M4A - Q8A, with complete loss of binding to the W5A variant, indicating that each of these positions is important for TCR binding. However, consistent with its restructured peptide interface, 1G4 α_58_β_61_ was substantially less sensitive to alanine substitution at Met4 (>25-fold difference) and Ile6 (>5-fold difference) relative to ADI-85747 and ADI-85753 (**Supplementary Figure 4B**), suggesting this heavily mutated benchmark had weaker contacts with the peptide at these positions.

However, as alanine scan assays only evaluate specificity for a small collection of highly related sequences, we sought to more comprehensively profile the specificity of these high-affinity TCR variants. We therefore screened each variant against peptide-randomized yeast-displayed pMHC libraries ^39, 40^ (**Figure 3C**). These libraries encoded a single pMHC per yeast and were fully randomized at all peptide positions except MHC anchor positions 2 and 9, which were partially fixed to retain peptide binding to HLA-A2. For each high-affinity TCR, libraries were subjected to four sequential rounds of MACS-based selections to enrich yeast populations encoding pMHCs that bound TCR tetramers (**Supplementary Figure 4C**). Selected populations were then deep sequenced to analyze the enriched amino acid profile at each peptide position (**Figure 3C**). No tetramer-binding population was enriched by MACS-based selections for parental 1G4 TCR (data not shown).

Overall, the three high-affinity 1G4 TCR variants enriched highly similar peptide motifs, with strong enrichment of wild-type residues at positions 5 and 8 (Trp and Gln, respectively), convergence on a small set of amino acids at peptide positions 4, 6, and 7, and many amino acids tolerated at positions 1 and 3 (**Figure 3C**). However, further analysis revealed subtle differences in the motifs enriched by ADI-85747 and ADI-85753 relative to 1G4 α_58_β_61_, particularly at positions 4 and 6, with wild-type residues Met4 and Ile6 significantly (*p* < 0.001) more enriched by our minimally mutated variants (**Figure 3D**). Instead, 1G4 α_58_β_61_ favored enrichment of amino acids with smaller side chains (Ala, Gly, Pro, Ser, and Thr) at position 4 and small polar uncharged residues (Asn, Ser, and Thr) at position 6. Few differences in positional enrichment were observed between ADI-85747 and ADI-85753, consistent with their highly similar predicted peptide interfaces (**Figure 3B, 3D**).

Despite these differences, it remained unclear whether the altered specificity of 1G4 α_58_β_61_ would translate into consequential differences in human off-target binding. We therefore evaluated binding to a panel of human off-target peptides predicted from the recognition motif of each high-affinity variant. Predictions were generated by converting enriched positional frequencies into log-fold enrichment scores (relative to unselected libraries) and searching the human proteome for matches to the enriched amino acids at each position, followed by filtering for predicted binding to HLA-A2, presence in the human peptidome, and overall similarity to the enriched motif (**Supplementary Figures 4D, 4E**). This computational pipeline yielded a test set of 47 unique off targets, including 44 not previously reported for parental 1G4 TCR ^41, 42^. Each high-affinity TCR bound to T2 cells loaded with either the wild-type (SLLMWITQC) or anchor-modified (SLLMWITQV) target peptide, as well as 3 previously reported off targets of parental 1G4 TCR (LRP2-derived VVNPWLTQV, COG7-derived TQIQWATQV, and KI67-derived FLTLWLTQV) ^41, 42^, suggesting TCR recognition was largely conserved during affinity maturation. (**Figure 3E**). In addition, we observed weak binding (5-15% normalized cell binding) to 5/44 newly predicted off targets (DYLT1-derived KVNQWTTNV, APCL-derived SIVTWLHQA, TAF1-derived SLAGWLPSS, MDN1-derived SLIQWLAAA, and KV401-derived SLLLWISGA) across the three high-affinity TCR variants. Parental 1G4 TCR displayed insufficient binding to known off targets under the conditions of this assay even when tetramerized and was therefore excluded from analysis (data not shown).

Binding to each of these 8 off targets was further confirmed and quantified via peptide-loaded monovalent kinetics assays. ADI-85747 and ADI-85753 displayed high specificity, with strong, picomolar binding to wild-type (SLLMWITQC) and anchor-modified (SLLMWITQV) target pMHCs and comparatively weak, nanomolar binding to 4 off targets, including the 3 off targets shared with parental 1G4 TCR and the KV401-derived peptide SLLLWISGA (**Figure 3F, Supplementary Figure 5**). By contrast, 1G4 α_58_β_61_ bound 6 off targets, including the 3 off targets shared with parental 1G4 TCR and 3 newly predicted off targets (DYLT1-derived KVNQWTTNV, APCL-derived SIVTWLHQA, and MDN1-derived SLIQWLAAA). It also bound 2/6 of its off targets with picomolar affinities (FLTLWLTQV K_D_ = 892 pM, VVNPWLTQV K_D_ = 400 pM) (**Figure 3F**, **Figure 3G, Supplementary Figure 5**). Most notably, while ADI-85747 and ADI-85753 maintained a 176-fold and 128-fold affinity gap, respectively, between the wild-type target and the LRP2-derived off target (VVNPWLTQV) pMHC, this affinity gap was reduced by over 50-fold (2.5 fold affinity gap) for 1G4 α_58_β_61_, highlighting a substantial loss of specificity (**Figure 3G**). Parental 1G4 TCR bound too weakly to each pMHC under the conditions of this assay for comparison (**Supplementary Figure 5**).

To assess whether the comparatively poor specificity 1G4 α_58_β_61_ was attributable to its excess mutations, including at its altered peptide-contacting interface, we evaluated off-target binding for its minimally mutated high-affinity revertant (α_58_β_61,min_) (**Supplementary Table 1**). This minimally mutated variant of 1G4 α_58_β_61_ – containing only 6/14 of its original mutations, including only 1/5 mutations in its peptide-contacting region – maintained strong, picomolar binding to the target peptides but displayed weakened affinity to 4/6 of its off targets (**Figure 3F**, **Figure 3G, Supplementary Figure 5**), albeit with newly emergent reactivity to the KV401-derived off-target SLLLWISGA, bringing its off-target reactivity more in line with ADI-85747 and ADI-85753. Most notably, this minimally mutated variant displayed substantially enhanced specificity against the LRP-2 derived off target VVNPWLTQV, with a 40-fold affinity gap relative to the wild-type target (**Figure 3G**). These results suggest that the poor specificity of 1G4 α_58_β_61_ is at least partially attributable to its excess mutations, including mutations at its altered peptide-contacting interface.

Collectively, our results demonstrated that high-affinity 1G4 TCR variants can retain highly specific pMHC binding, with off-target binding profiles that are largely reflective of their parental TCR. However, we found that this specificity is clone dependent, with our minimally mutated variants maintaining stronger interactions with the wild-type peptide, binding fewer human off-target peptides, and binding shared off targets with weaker affinities than a more heavily mutated benchmark. In addition, the more heavily mutated benchmark displayed diminished specificity at peptide positions surrounding its interface mutations and showed substantially reduced specificity for a human-derived off target in a manner directly attributable to its excess mutations, suggesting that limiting mutations at the peptide-contacting interface may help preserve the specificity of high-affinity soluble TCRs.

### Minimally mutated 1G4 TCR variants yield potent T cell engagers

To evaluate the functional potency of our high-affinity 1G4 TCR variants in a therapeutically relevant format, ADI-85747, ADI-85753, and 1G4 α_58_β_61_ were reformatted into bispecific T cell engagers (TCEs) and tested in redirected T cell cytotoxicity (RTCC) assays. TCEs were generated in the clinically validated ‘ImmTAC’ format ^2, 4^, with a single-chain anti-CD3 domain (clone UCHT1) linked to the N-terminus of the disulfide-stabilized soluble TCR through its beta chain (**Figure 4A**). TCEs were co-incubated with pre-activated CD8⁺ cytotoxic T cells and HLA-A2⁺ T2 cells loaded with anchor-modified NY-ESO-1 peptide (SLLMWITQV) (**Figure 4A**). All three high-affinity TCR variants induced potent cytotoxic T cell activation and target T2 cell killing, with single-digit picomolar half-maximal effective concentrations (EC_50_) (**Figure 4B, 4C, Supplementary Figure 6**). Each high-affinity TCE also induced a poly-functional T cell response, with robust secretion of pro-inflammatory cytokines IFN-γ, TNF-α, and IL-2 with single-digit or low double-digit picomolar EC_50_ values (**Figure 4D**). Across all metrics, ADI-85747 and ADI-85753 displayed equivalent or near-equivalent potencies to 1G4 α_58_β_61_, with all EC_50_ values within two-fold of the benchmark control. Each high-affinity TCE also displayed markedly increased potencies relative to a TCE generated with parental 1G4 TCR, which induced poor functional activity, with ∼1,000-fold weaker activation and target-cell killing EC_50_ values, and minimal secretion of pro-inflammatory cytokines (**Figures 4B-4D**). No activation, killing, or cytokine secretion was observed for a control TCE generated with an irrelevant TCR (clone JM22).

**Figure 4.**
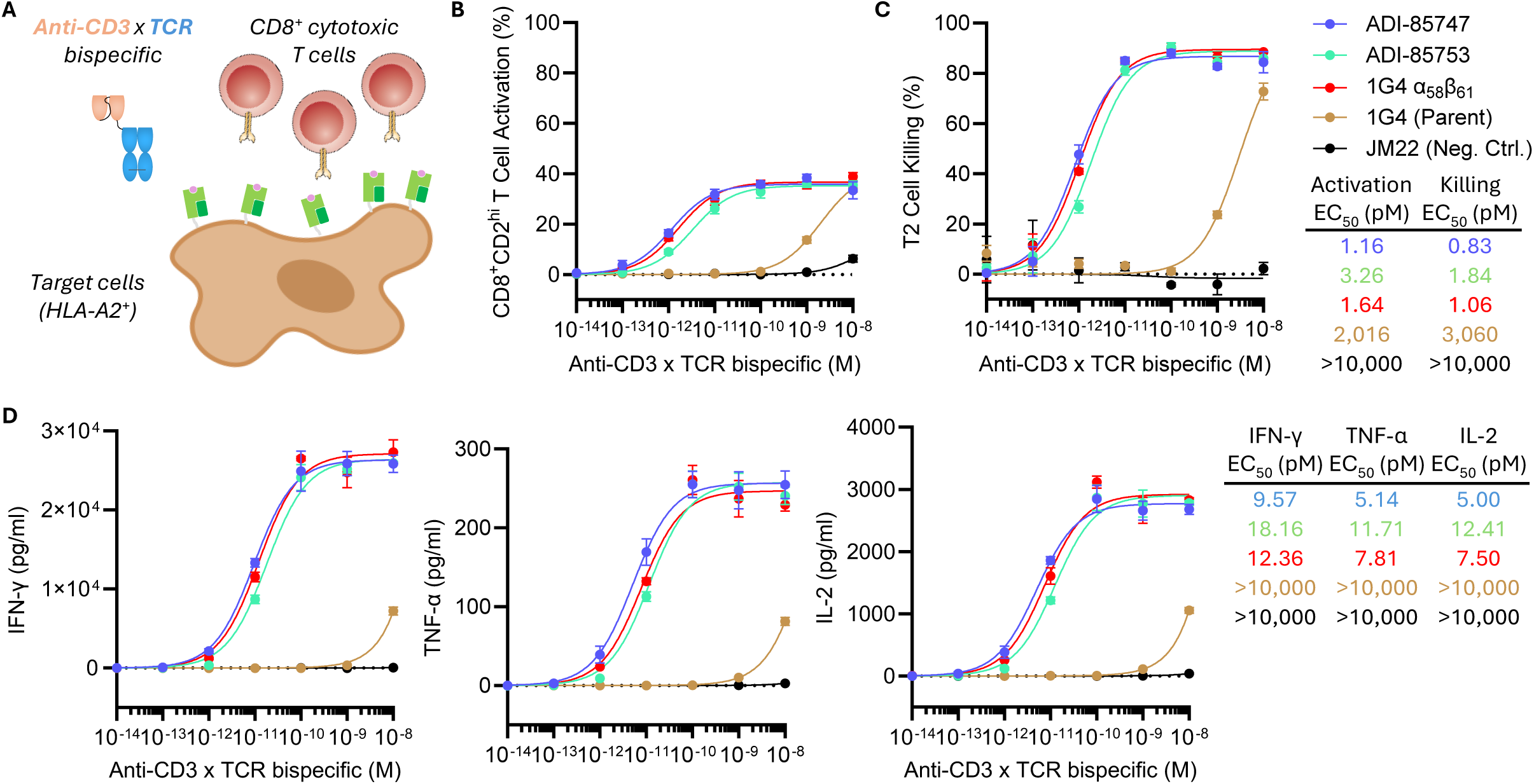
Functional testing of high-affinity 1G4 TCR variant-based T cell engagers. A) Schematic overview of functional testing of TCR-based T cell engagers in a clinically validated bispecific format, with soluble TCR linked to an N-terminal anti-CD3 moiety, co-incubated with pre-activated CD8^+^ cytotoxic T cells and anchor-modified target peptide (SLLMWITQV)-loaded T2 cells. B-C) Response curves for CD8^+^CD2^hi^ cytotoxic T cell activation (B) or T2-cell killing (C), as assessed by flow-cytometry following 24-hour co-incubation with titrated concentrations of indicated T cell engagers, with calculated half-maximal effective concentrations (EC_50_). Error bars represent standard deviation from three technical replicates. D) Concentration of pro-inflammatory cytokines IFN-γ, TNF-α, and IL-2 secreted into cell culture supernatant following 24-hour incubation with titrated concentrations of indicated T cell engagers, as assessed by electrochemiluminescence assays, with calculated EC_50_ values.

Together, these results demonstrated that our high-affinity minimally mutated 1G4 TCR variants can potently induce polyfunctional cytotoxic T cell activity in a clinically validated TCE format. They were also equipotent relative to a benchmark control that has previously shown potent cytotoxicity against multiple NY-ESO-1- and LAGE-1-positive tumor cell lines and provided protection in a mouse tumor model ^4, 23^, providing rationale for further evaluation of our high-affinity minimally mutated TCRs.

## Discussion

Soluble TCR-based T cell engagers (TCEs) require the affinity maturation of natively low-affinity receptors ^4^, yet affinity-matured TCRs have been associated with poor peptide specificities and, in extreme cases, with severe off-target toxicity ^10, 11^. However, it remains unresolved whether poor specificity is an inherent feature of high-affinity soluble TCRs or a consequence of specific mutations introduced during maturation. Here, we generated minimally mutated high-affinity variants of 1G4 TCR to investigate this question. We found that very high affinities (< 100 pM) could be obtained with as few as six substitutions, far fewer than the 14 substitutions carried by a previously derived high-affinity benchmark, 1G4 α_58_β_61_. Our minimally mutated variants exhibited improved peptide specificities relative to 1G4 α_58_β_61_ across multiple assays yet maintained equipotent functional activity in a clinically validated TCE format. These results suggest that the affinity-specificity tradeoff previously observed for affinity-matured 1G4 TCR variants ^13^ may be driven by individual mutations, rather than by high affinity alone, and that soluble TCR-based TCEs can attain high potencies without sacrificing specificity.

Deep mutational scanning provided a mechanistic basis for these observations, revealing that 1G4 TCR affinity maturation was primarily driven by a small collection of CDR sites outside the peptide-contacting interface. Notable, only 1/8 affinity-enhancing position was predicted to contact the peptide, albeit through its protein backbone rather than through its side chain ^27^, potentially limiting the impact of substitution on the peptide interface. The remaining affinity-enhancing positions were either MHC contacts or resided at intra-TCR interfaces, distal from the pMHC interface. Mutations at these sites may improve shape complementarity to the MHC or pre-organize the TCR interface for binding by stabilizing the conformation of its CDR loops, as previously proposed for affinity matured variants of 1G4 TCR and other second-shell affinity-enhancing TCR mutations ^34, 36, 37, 43, 44^. Affinity for this TCR was therefore accrued predominantly by optimizing MHC contacts or stabilizing the TCR itself, allowing the peptide-contacting interface to remain largely unaltered.

While previous reports propose that optimizing peptide contacts may be an ideal approach for achieving increased affinity while preserving specificity, and propose that optimizing MHC contacts may increase cross-reactivity by shifting binding energy towards the MHC at the expense of peptide dependency ^33^, these arguments largely center around the affinity maturation of a single HLA-A2 MART-1_26-35_-restricted TCR ^45, 46^, or on activation-based readouts that cannot distinguish biophysical specificity from functional specificity at high affinities ^9^. In contrast, our results suggest that MHC contacts can be optimized in the context of soluble TCRs without substantial loss of peptide specificity, and suggest that targeting peptide contacts alone may be insufficient for generating soluble TCR-based TCEs, as libraries built around peptide contacts reached an affinity plateau far short of the picomolar range required for potency ^5^. These results are consistent with previous reports of TCR variants that achieved relatively high affinities primarily through MHC-contacting CDR2 mutations without apparent loss of peptide specificity or alteration of their peptide-contacting interfaces ^36, 47^, and energetic modeling of affinity-enhanced TCRs demonstrating that energetic hotspots are largely conserved in engineered variants, with affinity gains arising primarily from new MHC contacts and from non-contact positions that pre-organize CDR loops ^34^.

Instead, our results suggest that mutations at the peptide-contacting interface, especially excess mutations that do not contribute to enhanced affinity, may weaken TCR specificity by altering peptide recognition. Our DMS-guided reversion of 1G4 α_58_β_61_ supported these conclusions, identifying numerous mutations in the altered peptide-contacting regions of 1G4 α_58_β_61_ that were unnecessary or even detrimental to its affinity, consistent with previous energetic modeling of this clone ^34^. Our specificity screens also localized the comparatively poor peptide specificity of 1G4 α_58_β_61_ to positions that neighbor these non-essential CDR3 substitutions, linking its high mutational load at its peptide-contacting interface to its weakened specificity. These results therefore provide cause for caution when optimizing the peptide-contacting interface of TCRs and suggest that careful control over mutational burden across the entire TCR interface provides an ideal framework for achieving high affinity while preserving peptide specificity.

These differences in specificity between high-affinity 1G4 TCR variants were reinforced by our comprehensive off-target profiling. By combining fine specificity screening with proteome-scale off-target predictions and quantitative peptide-loaded kinetics, we revealed subtle but noteworthy differences in their off-target binding profiles. While each high-affinity variant retained relatively selective binding overall, binding to only 4-6 off targets each, 1G4 α_58_β_61_ bound the greatest number of human-derived off targets, including 3 off targets not previously reported for parental 1G4 TCR ^41, 42^. It also bound two off targets with picomolar affinities, contrasting with the comparatively weaker nanomolar affinities of our minimally mutated variants. Furthermore, the specificity of 1G4 α_58_β_61_ was exceeded by its minimally mutated high-affinity variant, α_58_β_61,min_, which displayed improved specificity against 4 off targets. These differences were most pronounced for the LRP2-derived off target HLA-A2 VVNPWLTQV, which 1G4 α_58_β_61_ bound over 100 times stronger than ADI-85747 and ADI-85753, and 25 times stronger than its minimally mutated revertant, α_58_β_61,min_, again linking its excess mutations to increased cross-reactivity. While the clinical relevance of this finding is unknown, the ability of human cells to naturally process and present this off-target peptide ^42^ provides reason for caution. These findings also highlight the importance of proteome-scale specificity screening during lead selection, as 1G4 α_58_β_61_ did not display off-target binding to a small panel of irrelevant HLA-A2-restricted peptides in previous reports ^23^, and four of our validated off targets were not previously reported for 1G4 TCR, with 2/4 not previously reported for any 1G4 TCR variant ^41, 42, 48^.

These specificity findings should be interpreted in the context of their format and the intrinsic cross-reactivity of TCR recognition. Degeneracy is a fundamental feature of T cell recognition rather than an artifact of engineering, with even natural TCRs able to recognize up to a million unique peptides per MHC allele ^49, 50, 51^. As such, no TCR is expected to be truly monospecific, and accordingly, many of the off-target interactions we observed for our high-affinity variants were inherited from their parental TCR. However, as affinity maturation pushes TCRs beyond their natural affinity range and subverts thymic safeguards against autoreactivity, it is essential to limit emergent cross-reactivity and characterize any specificity changes introduced by maturation. In addition, cell-based activation and soluble TCE-based cytotoxicity are driven by independent mechanisms ^5^, and therefore specificity assessments for these formats should be treated independently. For example, while the high-affinity variant 1G4 α_58_β_61_ drove a complete loss of antigen specificity in a cellular context ^9^, it largely retained selective binding in our specificity assays and did not drive killing of NY-ESO-1- and LAGE-1-negative lines as a soluble TCE in previous reports ^23^. These results are consistent with the safety of the clinically validated high-affinity soluble TCR-based TCE tebentafusp ^2, 52^, suggesting that high-affinity is not inherently linked to poor specificity in a soluble context.

Lastly, by combining a comprehensive off-target screening pipeline with our minimal-mutation maturation strategy, we provided synergistic means to de-risk the generation of high-affinity TCRs. Our yeast-based workflow was central to this strategy, enabling simultaneous diversification of all six CDRs, deliberate control of mutational load, and precise enrichment of high-affinity populations via FACS-based selections. This contrasts with the previously described phage-display workflow that generated 1G4 α_58_β_61_ and other high-affinity soluble TCRs ^4, 18, 53^. In that workflow, maturation was limited to a subset of CDRs and bulk CDR diversification yielded highly mutated TCRs that may contain detrimental excess mutations, as observed for 1G4 α_58_β_61_. It also contrasts with a previously described single-chain TCR variable-domain (scTv)-based yeast-display platform that failed to express 1G4 TCR ^17, 54^, highlighting the benefits of disulfide-stabilized constant regions and IgG Fc-linkage in the previously described TCR-Fc format ^19^. The ability of deep mutational scanning to pinpoint affinity enhancing mutations may further improve upon this workflow, enabling precise enumeration of beneficial mutations to design truly optimal minimally mutated variants that maximize affinity and retain peptide specificity, especially when combined with structural insights and computational modeling ^43, 55^. However, our results show that careful accounting of binding cooperativity between positions is needed to capture all affinity-enhancing substitutions, and that careful selection of enrichment ratio cutoffs is needed to avoid non-essential mutations.

Collectively, our results provide key insights into optimal strategies for generating high-affinity soluble TCRs. By employing a minimal-mutation maturation strategy and conducting comprehensive off-target specificity screens, we identified high-affinity 1G4 TCR variants that exhibited improved specificity over a previously derived high-affinity benchmark yet retained equipotent activity in a clinically validated TCE format. While further investigation is needed to determine whether other TCRs can similarly benefit from this minimal-mutation maturation strategy, we expect this approach to be readily applicable to other pMHC-targeting domains, including related modalities such as TCRm antibodies, thereby broadly informing the development of potent and specific pMHC-targeting therapeutics.

## Limitations

Our conclusions are drawn from a single pMHC-TCR pairing, and the applicability of our minimal mutation affinity maturation strategy to generate high-affinity TCRs with high specificity for other TCRs and pMHC targets remains to be established. Although extensive, our specificity assessments relied on recombinant pMHC, peptide-loaded T2 cells, and computational proteome scanning, and therefore do not fully recapitulate endogenous antigen processing and presentation. Additionally, we did not assess potential alloreactivity against non-HLA-A2 alleles or cross-reactivity with human tissues, so additional assays would be required for clinical de-risking. Finally, the structural interpretation of DMS-enriched mutations and the peptide-contacting interfaces of ADI-85747 and ADI-85753 relied in part on computational modeling, rather than experimentally determined structures. While our reversion studies support a causal link between peptide-interface mutations and specificity loss, a complete substitution-by-substitution dissection was beyond the scope of this study.

## Methods

### Recombinant antigens and purified peptides

Recombinant HLA-A2 NY-ESO-1 C9V (SLLMWITQV; Cat# TB-M105-M2, #MHC-HM40NB), HLA-A2 NY-ESO-1 (SLLMWITQC; Cat #MHC-HM405B), HLA-A2 MART-1 A27L (ELAGIGILTV; Cat# TB-0009-M2) biotinylated monomers were purchased from MBL International and Kactus Bio. Peptide-loaded HLA-A2 reagents were generated by incubating 500 nM peptide-ready HLA-A*02:01 easYmer (ImmunAware, Cat#1002-01) with 4 µM peptide at room temperature for 48 hours. All peptides were synthesized by GenScript USA and reconstituted to 2 mg/mL following manufacturer’s recommendations.

### Cloning, expression, and purification of TCR-Fc proteins

TCR-Fc proteins were generated with alpha and beta variable domains and engineered TRAC and TRBC1 constant domains, truncated directly upstream of their native intrachain disulfide and stabilized with an engineered disulfide between T48αC and S57βC^26^. Alpha constant domains were linked to an IgG1 N297A aglycosylated Fc via a C-terminal G_4_S linker. Gene fragments encoding alpha- and beta-chain variable regions (Vα and Vβ) and overlap regions homologous to linearized alpha constant (TRAC)-Fc and beta constant (TRBC) vectors were purchased from IDT and cloned into *S. cerevisiae* by chemical transformation ^56^. For each transformation, 1 × 10^6^ yeast cells were resuspended in 240 μL of 50% (w/v) polyethylene glycol 3350 (Sigma-Aldrich, Cat# 202444), 36 μL of 1 M lithium acetate (Sigma-Aldrich, Cat# 517992), 10 μL of denatured single-strand DNA (Invitrogen, Cat# 15632011), 67 μL of sterile water, 200 ng of linearized expression vector, and 100 ng each of the Vα and Vβ gene fragments, followed by a 45-minute incubation at 42°C. Transformed cells were washed twice in sterile water, plated on selective SDCAA media (6.7 g/L Yeast Nitrogen Base, 4.0 g/L drop out amino acid mix, 7.3 g/L NaH2PO4, 5.4 g/L Na2HPO4, 4% w/v dextrose), recovered for two days at 30°C. Individual colonies were sequence confirmed by Sanger sequencing.

TCR-Fc proteins were expressed and purified using conditions previously described for the expression and purification of monoclonal antibodies in *S. cerevisiae* ^25^. Briefly, yeast cultures were incubated in 24-well plates placed in Infors Multitron shaking incubators at 30°C, 650 rpm, with 80% relative humidity. After 6 days, supernatants containing the TCR-Fc proteins were harvested by centrifugation and purified by protein A-affinity chromatography. Bound TCR-Fc was eluted with 200 mM acetic acid containing 50 mM NaCl (pH 3.5) and 250 mM HEPES (pH 8.0), then buffer-exchanged into phosphate-buffered saline (PBS; pH 7.0).

### Design, generation, and sequencing of affinity maturation libraries

To build minimal mutation affinity maturation libraries, complementarity determining regions (CDRs) 1, 2, and 3 of the alpha- and beta-chain variable (Vα and Vβ) regions were diversified via oligo-based mutagenesis using NNK-randomized oligo pools encoding 0-1 amino acid substitutions per oligo (IDT). Overlap-extension PCR was used to assemble and amplify forward-sense CDR oligos and reverse-sense framework region (FR) 1-4 oligo pools. For CDR1-3 / HV4 diversified libraries, additional oligo pools were generated for the HV4 region of the alpha or beta FR3 ^32^. For peptide-contact libraries, diversification was limited to peptide-contacting positions in CDRs 1 and 3, as defined below, with up to 0-1 mutations in each CDR1 and 0-2 mutations in each CDR3. Diversified Vα or Vβ amplicons were combined with linearized TRAC-Fc or TRBC vectors and electroporated into yeast containing the unmutated (parental) partner chain to generate α- or β-diversified cycle 1 libraries with approximately 2 x 10^7^ unique clones, as previously described ^25^.

Briefly, *S. cerevisiae* cells were inoculated at an OD_600_ density of 0.5 in yeast peptone dextrose (YPD) media and incubated overnight in shaker flasks at 30°C, 200 rpm. The next day, the culture was refreshed at 0.5 OD_600_ in YPD and incubated for 4 hours to achieve log-phase growth. Yeast cells were harvested by centrifugation at 2400 x g for 5 minutes, washed twice with sterile water, and conditioned for electroporation by incubating in 0.1 M lithium acetate and 10 mM DTT solution for 10 minutes. Yeast were then washed twice with ice-cold sterile water and resuspended in cold 10 mM lithium acetate solution. Vector and insert DNA were added to 1 x 10^9^ electrocompetent yeast cells in an electroporation cuvette (BTX, Cat #45-0141) and electroporated at 0.5 kV, 2000 μF. Electroporated cells were recovered with three washes in warmed YPD media and recovered at 30°C for 1 hour. Finally, cells were collected by centrifugation, resuspended in selective SDCAA media, and incubated in shaking flasks for 48 hours at 30°C, 180 rpm.

Following cycle 1 selections, the Vα or Vβ regions of clones enriched in α- or β-diversity library selections, respectively, were extracted by PCR and re-electroporated into yeast with linearized constant region vectors to generate combinatorial α/β-diversified cycle 2 libraries. Following cycle 2 selections, the Vα and Vβ chains of enriched clones were extracted by PCR and used as templates for CDR-shuffle reactions, as previously described ^28^. Individual CDRs were extracted from pooled Vα or Vβ amplicons by PCR and reassembled by overlap-extension PCR with unmutated reverse-sense FR region oligo pools. Recombined Vα and Vβ products were transformed with linearized vector into yeast, generating combinatorial α/β-diversified cycle 3 libraries. For all affinity maturation cycles, sorted yeast from the terminal round(s) of selection were resuspended in SDCAA media and plated on selective media agar plates for single colony isolation and Sanger sequencing.

Deep mutational scanning (DMS) affinity maturation libraries were similarly generated, with cycle 1 CDR oligos designed to encode 0-1 mutations (excepting Cys, Met, Trp) per oligo, but with only one CDR diversified per library. Diversified libraries were pooled by chain to generate α- or β-diversified DMS libraries. Following cycle 1 selections, nested PCR reactions were used to extract Vα or Vβ regions of enriched clones and add sample barcodes and Illumina i5/i7 adaptor sequences. Amplicons were purified using AMPure XP beads (Cat# A63881), according to manufacturer’s instructions, and sequenced on an Illumina NextSeq using paired-end Nextseq 2000 600-cycle kits (Illumina, Cat# 20075295). Paired-end sequences were merged, de-multiplexed by sample, aligned to wild-type Vα or Vβ sequences, and filtered on reads containing ≤ 1 amino-acid mutation. Normalized enrichment ratios were generated by comparing the frequency of each amino acid substitution in the terminal selection outputs with their frequency in the unselected libraries, followed by normalization to the relative frequency of the unmutated (parental) construct. Substitutions with less than 500 associated reads in the unmutated libraries or outside of CDR regions were excluded from analysis.

For cycle 2 DMS-guided affinity maturation libraries, enumerated combinations of DMS-enriched substitutions were synthesized as CDR oligo pools with up to 3 amino-acid substitutions per oligo. Each chain was assembled independently by overlap-extension PCR then pooled with linearized vectors and electroporated into yeast to generate combinatorial α/β-diversified cycle 2 DMS libraries. Sorted yeast from the terminal round of selection were resuspended in SDCAA media and plated on SDCAA selective media agar plates for single colony isolation and Sanger sequencing.

### Selection of affinity maturation libraries

Affinity maturation libraries were subjected to iterative enrichment of HLA-A2 NY-ESO-1 C9V (SLLMWITQV)-binding populations via magnetic-activated cell sorting (MACS) or fluorescence-activated cell sorting (FACS). For all selections, 10-fold excess yeast were sampled at each round relative to their estimated diversity to ensure sampling of all variants. For MACS-based selections, streptavidin microbeads (Miltenyi Biotec, Cat #130-048-102) were pre-complexed with biotinylated pMHC monomer on ice for 20 minutes. Yeast were incubated with pMHC-coated microbeads for 1 hour at room temperature on a rotating stand mixer, then pelleted (2400 x g, 5 min) and resuspended in 5 mL ice-cold PBSF (PBS supplemented with 0.1% [w/v] bovine serum albumin). Yeast-bead mixtures were applied to magnetic LS columns (Miltenyi, cat #130-042-401) and washed three times with 3 mL ice-cold PBSF. Bound yeast were eluted by applying 5 mL SDCAA to the column off-magnet and eluted yeast were re-cultured in shaker flasks for 48 hours at 30°C, 180 rpm.

FACS-based selections were conducted with decreasing concentrations of tetrameric or monomeric pMHC antigens to identify high-affinity binders. Tetrameric antigens were formed by pre-complexing biotinylated pMHC monomers with streptavidin-APC (Invitrogen, Cat# S32362) on ice for 20 minutes at a 4:1 molar ratio. Yeast were incubated with pMHC antigens at room temperature under equilibrium binding conditions, washed twice with ice-cold PBSF, and labeled with anti-Cβ1 TCR-PE (BD Pharmingen, Cat# BDB565776), propidium iodide (Invitrogen, Cat # P1304MP), and streptavidin-Alexa Fluor 633 (Invitrogen, Cat #S21375) for monomer conditions for 15 minutes on ice. Labeled yeast were washed twice, resuspended in PBSF, sorted on a BD FACS Aria II (Becton Dickinson), and recovered in shaker flasks for 48 hours at 30°C, 180 rpm. Gates were drawn to isolate populations with improved binding over parental 1G4 TCR-Fc, which was incubated at matched antigen concentrations at all rounds.

### Mammalian cell expression and purification of TCR-based proteins

1G4 TCR and high-affinity variants were expressed as monovalent Fab (fragment of antigen binding)-equivalent proteins and bispecific T cell engagers. For Fab-equivalent proteins, the Vα- or Vβ-encoding gene fragments were subcloned into disulfide-linked truncated alpha- and beta-constant domain vectors with a C-terminal Avi Tag and 8x His tag on the alpha chain. For bispecific T cell engagers, disulfide-linked truncated alpha- and beta-chains were cloned into vectors encoding an N-terminal anti-CD3 scFv (clone UCHT1) and a flexible G_4_S linker on the beta chain and a C-terminal 8x His Tag on the alpha chain. Sequence-verified plasmids were transiently transfected into Chinese Hamster Ovary suspension (CHO-S) cells. After 9 days, culture supernatants were clarified by centrifugation. TCR proteins were captured from clarified supernatants by nickel-sepharose resin (Cytiva, Cat# 17531805) and eluted into PBS containing 250 mM imidazole. Fab-equivalent proteins were biotinylated via enzymatic addition using BirA biotin-protein ligase reaction kits (Avidity, LLC), according to manufacturer’s instructions. Proteins were further purified by size exclusion chromatography (SEC) to at least 95% purity.

### Monovalent Carterra kinetics

High-throughput multi-concentration SPR-based kinetic experiments were performed using a Carterra LSA or LSAxT system equipped with an HC30M sensor chip, as previously described^57^. To prepare the chip surface, the single flow cell (SFC) and 96 channel printhead (96PH) were primed with run buffer (HBSTE; 10 mM HEPES pH 7.4, 150 mM NaCl, 3 mM EDTA, 0.01% Tween 20; Carterra USA). The capture surface was prepared in the SFC by standard amine-coupling of a goat anti-human IgG Fc-specific polyclonal antibody (Jackson ImmunoResearch cat# 109-005-098) to create capture sites over the entire chip surface, as follows. The chip was activated with a 5-min injection of a freshly prepared 1:1 (v/v) mixture of 0.4 M EDC + 0.1 M N-hydroxysulfosuccinimide (SNHS) in 0.1 M 2-(N-morpholino) ethanesulfonic acid (MES) pH 5.5. Then, goat anti-human IgG Fc was diluted to 50 μg/mL in 10 mM sodium acetate pH and coupled for 7 min. Excess reactive ester sites were blocked with a 10-min injection of 1 M ethanolamine HCl pH 8.5.

Kinetic measurements were performed at 25°C with the sample compartment held at 20°C for the duration of the experiment. The TCR-Fc proteins were prepared at 2–5 μg/mL in run buffer and captured onto individual spots for 6 min using the 96PH. Five or six concentrations of refolded HLA-A2 NY-ESO-1 C9V monomer (analyte) were prepared in a 4-fold dilution series starting at a top concentration of 400, 100, or 50 nM. A 0 nM concentration was added to each run and used for reference subtraction. These analytes were injected for 5 min and then allowed to dissociate for 5 - 60 minutes. Samples were injected in order of ascending concentration without regeneration between concentrations. Binding data from the local reference spots (interspots, representing the naked capture reagent) were subtracted from the active spots (Regions of Interest, ROIs) and the nearest buffer blank analyte responses were subtracted to double-reference the data. The double-referenced data was x- and y-axis aligned and then fit globally to a 1:1 Langmuir binding model using Carterra Kinetics software (version 2.0.0.5078) providing an association rate constant (k_on_), dissociation rate constant (k_off_), and maximum response (R_max_) value for each spot. Equilibrium dissociation constants (K_D_) for each interaction were calculated as k_off_/k_on_.

### Monovalent Biacore kinetics

SPR-based Biacore kinetic analyses were conducted at 25°C in an HBS-EP+ running buffer system (10 mm HEPES pH 7.4, 150 mm NaCl, 3 mm EDTA, 0.05% Surfactant P20) using a Biacore 8K optical biosensor (Cytiva USA). Refolded or peptide-loaded pMHC complexes were immobilized to a Ni-NTA sensor chip to a response level of ∼100 response units (RU). Seven concentrations of monovalent TCR proteins ranging from 1 – 64 nM (2-fold dilutions in running buffer), 10 – 640 nM (2-fold dilutions in running buffer), or 0.11 – 81 nM (3 fold dilutions in running buffer) were injected over the flow cell for 3 minutes (30 µL/min), with dissociation monitored for 30, 60, or 120 minutes. Blank samples (0 nM) were injected over flow cells (3 minutes at 30 µL/min) and used for reference subtraction. All surfaces were regenerated via two injections (10 seconds at 50 µL/min) of 10 mM glycine, pH 5.5. The resulting data were double-reference subtracted and fit to a 1:1 binding model using Biacore Insight Evaluation Software.

### Avid Octet kinetics

Apparent affinities (K_D,App_) for 1G4 TCR and associated single-substitution variants were measured by biolayer interferometry on a Fortebio Octet HTX (Sartorius) in an avid orientation, with all binding steps performed at 25°C with orbital shaking at 1000 rpm, and all reagents formulated in PBSF. Streptavidin biosensors (Sartorius, Cat #18-5019) were used to immobilize biotinylated pMHC (100 nM, 1.0 to 1.2 nm) and then incubated in PBSF for a minimum of 30 min. After a short (60 second) baseline step in PBSF, the antigen-loaded biosensors were exposed to the TCR-Fc at 300 nM (180 seconds) then dipped into PBSF to measure dissociation (600 seconds) of the TCR-Fc from the biosensor surface. For binding responses exceeding 0.1 nm, data were aligned, interstep corrected (to the association step), and fitted to a 1:1 binding model using the ForteBio Data Analysis Software.

### Computational modeling and analysis of TCR-pMHC complexes

1G4 variant TCR-pMHC complex structures were modeled with TCRmodel2 ^35^ using default settings for class I complexes. The top ranked model from 5 seeds was used for analysis. Peptide contacts were analyzed in PyMOL software (Schrödinger, Inc) and were defined by peptide inter-residue distance < 5Å and differential relative per-residue solvent-exposed surface area (SASA) ≥ 10% in the absence of peptide.

### pMHC single-chain trimer library design, selections, and sequencing

Display and selection of HLA-A*02:01 pMHC libraries were performed as previously described ^40, 58, 59^. Briefly, plasmid encoding for the expression of a pMHC single-chain-trimer - Aga2p fusion protein was placed under a GAL1 promoter. Vectors encoded either KISH or SRL1 signal peptides in place of the canonical AGA2 signal peptide to minimize peptide-specific expression bias, as previously described ^59^. All elements of these recombinant proteins (peptide, β2M, MHC, Myc epitope, Aga2p) were connected through GS-linkers and the MHC protein contained a Y84A mutation. This mutation creates an opening for a linker to thread between the C-terminal end of the peptide, through the end of the peptide binding groove, to β2M to generate a single-chain trimer. Libraries were diversified by PCR of a peptide-less construct using degenerate codon oligos (IDT), encoding all amino acids at all positions excepting positions 2 and 9, which were semi-fixed to ensure peptide loading. PCR products encoded homology to plasmid vector. Linearized vector and purified insert DNA were electroporated into yeast with a 20-fold excess of purified insert.

Following electroporation, each library was grown at 30°C in SDCAA media until saturation. The library was then diluted to an OD_600_ of 0.5 and pMHC display was induced by culture in SGCAA media (6.7 g/L Yeast Nitrogen Base, 4.0 g/L drop out amino acid mix, 7.3 g/L NaH_2_PO_4_, 5.4 g/L Na_2_HPO_4_, 2% galactose; pH 5.5) at 20°C for 48 h. Yeast libraries were then iteratively selected with biotinylated TCRs by MACS, with yeast in >10-fold excess of the estimated library diversity to ensure library coverage. For rounds 1-3 of MACS, streptavidin microbeads (Miltenyi Biotec, Cat #130-048-102) were pre-complexed with biotinylated TCR before incubation with yeast libraries for 1 hours on a stand-mixer at 4°C. For round 4, yeast were incubated for 2 hours on a stand-mixer at 4°C with at a 5:1 molar ratio of biotinylated TCR (500 nM) to AlexaFluor647-conjugated streptavidin (100 nM). Stained yeast were then incubated with anti-AlexaFluor647 microbeads (Miltenyi Biotec, Cat #130-091-395) for 15 minutes on a stand-mixer to enrich TCR tetramer-binding populations. For all rounds, yeast-bead mixtures were washed, applied to magnetic LS columns (Miltenyi Biotec, Cat# 130-042-401), washed three times with cold FACS buffer (PBS with 0.5% bovine serum albumin and 2 mM EDTA), and bound yeast were eluted off magnet in 5 mL FACS buffer. Prior to round 2 and round 3, libraries were incubated with bare streptavidin for 1 hour and pre-cleared on selection columns to remove streptavidin-binding populations. After all selections, enriched yeast were re-cultured in a shaking incubator for 48 hours at 30°C.

Unselected and selected yeast populations were harvested for plasmids using a Zymoprep yeast plasmid miniprep II kits (Zymo Research, Cat# D2004). The constructs were amplified from the recovered plasmids for next-generation sequencing in a nested PCR reaction that added dual-indexed adaptors to multiplex individual populations in a single sequencing run. Amplicons were sequenced by Genewiz (Azenta Life Sciences) on an Illumina MiSeq (Illumina) with a paired-end MiSeq v2 300 bp kit (Illumina, Cat# MS-102-2002). Raw paired-end reads were merged using FLASH ^60^ then demultiplexed and aligned to references.

### Proteome-scale off-target predictions

Normalized positional enrichment ratios calculated from the terminal round of pMHC library selections were converted into a position-specific scoring matrix (PSSM) by logarithmic transformation, with all values set to zero for semi-fixed MHC anchor positions 2 and 9. Residues meeting a threshold of log-normalized enrichment ratio > 0 (enriched in terminal selections relative to unselected library) were used to build peptide search motifs, with all positions tolerated at semi-fixed MHC anchor positions. Motifs were queried against the *Homo sapiens* (NCBI Taxonomy: 9606) UniProtKB database using ScanProSite ^61^ and candidate hits were filtered for predicted HLA-A2 binding by NetMHCPan4.1 EL (Rank < 2) ^62^ and presence in the Human PeptideAtlas human peptidome dataset ^63^. Peptides observed in the unselected libraries or filtered ScanProSite-predicted peptides were scored with log-converted PSSMs by summing across equally weighted positions. Predicted peptides were evaluated by Z-score tests against the null distribution of unselected peptides, and peptides with statistically significant scores (*p* < 0.05, false discovery rate 0.05) were selected for evaluation.

### Peptide-loaded T2 cell binding assays

TAP-deficient T2 lymphoblast cells (174 x CEM.T2; ATCC CRL-1992) were maintained in Iscove’s Modified Dulbecco’s Medium (ATCC, Cat# 30-2005) supplemented with 20% fetal bovine serum (FBS; BioWest). Frozen aliquots of 1 x 10^7^ T2 cells were thawed and washed twice in warm DPBS (Dulbecco’s Phosphate-Buffered Saline; Gibco Cat# 14190) + 10% FBS. Cells were pelleted (500 xg, 10 min, 37°C) and resuspended in warm RPMI (Gibco, Cat# 11875093) + 10% FBS + 1% DMSO media to a density of 1×10^6^ cells/mL. Peptides stock solutions were diluted into cell media to a final peptide concentration of 10 μM. The mixture was incubated for 1 hour at 37°C, then washed and resuspended into PBSF. For each test condition, 1×10^5^ cells were incubated on ice for 30 min with yeast-produced TCR-Fc or mammalian-produced biotinylated TCR Fab at titrated EC_80_ concentrations, which were calculated for the anchor-modified target peptide (SLLMWITQV). Cells were washed twice in PBSF and stained on ice for 15 minutes with propidium iodide (Invitrogen, Cat # P1304MP) and either streptavidin-Alexa Fluor 633 (Invitrogen, Cat #S21375) for biotinylated TCR or anti-Cβ1 TCR-PE (BD Pharmingen, Cat# BDB565776) for TCR-Fc proteins. Cells were washed twice and resuspended in PBSF, then analyzed by flow cytometry on a BD FACSCanto II (BD Bioscience). Binding was quantified as median fluorescence intensity (MFI) using FCS Express (De Novo Software). Each condition was assayed in technical duplicates across two independent experimental replicates, alongside a no-peptide control for each TCR to establish background binding MFIs for every TCR. Peptide-pulsed T2 cell binding for a given TCR was then calculated as follows:

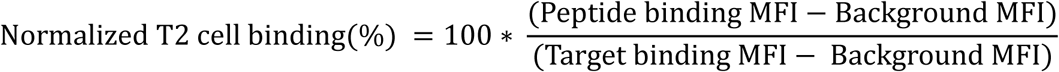

### Redirected T cell cytotoxicity (RTCC) functional assays

Frozen aliquots of T2 lymphoblast target cells (174 x CEM.T2; ATCC CRL-1992) were thawed, washed twice in DPBS + 10% FBS, then resuspended in unsupplemented DPBS at 2 x 10^6^ cells/mL. Cells were incubated in the dark with 2 µM CellTracker Violet BMQC Dye (ThermoFisher, Cat# C10094) for 30 minutes at 37°C. Labeling reactions were quenched by dilution into 50 mL warmed RPMI + 10% FBS media. Labeled cells were pelleted (500 xg, 10 min, 37°C), washed twice, resuspended in RPMI + 10% FBS + 1% DMSO media, then incubated with peptide as described above. Primary human cytotoxic CD8^+^ T cells (Stemcell Technologies, Cat# 70030) were pre-activated for 10 days and frozen down, as previously described ^64^, thawed, then washed twice and resuspended in warm RPMI + 10% FBS medium. Pre-activated T cells, peptide-loaded T2 cells, and titrated concentrations of bispecific TCE samples in matched media were combined in a 96-well plate (Falcon, Cat#353072) containing 200 µL/ well to an effector: target ratio of 5:1 (50,000 CD8+ T cells, 10,000 T2 cells). Cells were co-incubated with TCE, media only, or 5 µL of human CD3/CD28 T Cell Activator reagent (ImmunoCult™, Cat# 10991) for 24 hours 37°C. Cells were centrifuged (500 xg, 10 min, 4°C) and supernatants were collected and frozen at -80°C for multiplexed cytokine analysis. Cells were resuspended in ice-cold PBSF and stained on ice for 15 minutes with propidium iodide (Invitrogen, Cat # P1304MP), anti-human CD25-PE (Biolegend, Cat#302606), anti-human CD69-APC (Biolegend, Cat#310910), anti-human CD2-FITC (Biolegend, Cat#300206), and anti-human CD8-BV785 (Biolegend, Cat. #344740). Stained cells were washed twice and resuspended in PBSF for immunophenotyping on a BD FACSCelesta Cell Analyzer (BD Biosciences). Activated cytotoxic T cells were defined by the proportion of CD25^+^CD69^+^ cells among CellTracker^−^PI^−^CD8^+^CD2^hi^ cells, reference subtracted to the proportion of activated cells in the no TCE conditions. Live and dead T2 cells were defined as CellTracker^+^PI^−^ or CellTracker^+^PI^+^ cells, respectively, and cytotoxicity was defined by the proportion of dead cells, reference subtracted to the proportion of dead cells in the no TCE conditions.

Secreted IFN-γ, TNF-α, and IL-2 were measured with a V-PLEX Human Custom Biomarkers Kit (Meso Scale Discovery), following the manufacturer’s protocol. Supernatants were diluted ten-fold in a 96-well V-bottom plate (Greiner Bio-One). A serial four-fold dilution of the standard provided in the kit was also prepared. MSD plates were washed 3 times with MSD wash buffer and 50 µL of each dilution and standards were transferred onto the assay plate and incubated with shaking (700 rpm) at room temperature (22–25°C) for 2 hours. After three washes, 25 µL of detection antibody solution was added and incubated for 2 hours under the same conditions as the first incubation. Unbound antibody was then discarded, and 3 more washes were performed. Each well received 150 µL of surfactant-containing read buffer immediately before reading bound antibody signal on a Meso Sector S 600 MM instrument (Meso Scale Discovery). Cytokine concentrations were calculated against cytokine standard dilutions and reference subtracted to cytokine concentrations in no TCE conditions. EC_50_ values for activation, cytotoxicity, and cytokine secretion were calculated by fitting to three-parameter dose-response curves in Prism software (GraphPad). All conditions were evaluated in technical triplicates across two independent experiments.

## Supporting information

Raw data file

## Contributions

C.G.R., J.C.G., A.S., E.K., and M.E.B. conceptualized and designed the study. M.S., S.P.R., and S.W. cloned constructs. S.P.R. and S.W. generated and selected 1G4 TCR affinity maturation libraries. V.Q. and C.L.A. designed and performed bispecific TCE functional tests. A.L. and M.B. performed cytokine quantification. A.C., E.P., K.C.B, and P.V.H. designed and selected pMHC libraries. K.S., A.G., C.H. and T.B. prepared samples for deep sequencing and analyzed deep sequencing data. M.S. and C.G.R performed computational off-target searches. M.S. and S.P.R. performed T2 cell binding assays. E.M., I.B., E.P. and M.B. performed and analyzed kinetic analyses. M.M., N.A., and B.S. produced and purified proteins. M.S. and C.G.R. prepared figures and drafted the manuscript, and all authors reviewed and revised the manuscript.

## Acknowledgements

We thank J. Rose, C. Berman, C. Stein, and the Dartmouth Cancer Center Genomics and Molecular Biology Shared Resource for deep sequencing of TCR libraries. We also thank P. Sackett, C. Strong, and the members of Adimab’s Molecular CORE team for cloning of TCR expression vectors and sequencing of TCR clones, as well as H. Green, S. Lin, and Adimab’s High Throughput Expression teams for production, biotinylation, and purification of TCR proteins. We thank Tamarind Bio for implementing and hosting TCRmodel2. M.E.B. was supported by the NIH Director’s New Innovator Award (DP2-AI158126). This work was additionally supported in part by the Koch Institute Support (core) Grant P30-CA14051 from the National Cancer Institute.

## Data and code availability

Sequences for affinity-matured TCR variants are provided in Supplementary Tables 1 and 2. Raw SPR sensorgrams for target and off-target interactions are shown in Supplementary Figure 5. NGS data has been deposited in NCBI BioSample database under accession numbers SAMN66200818 - SAMN66200827 (PRJNA1578279). Non-standard analysis scripts have been deposited at github.com/adimabllc. All raw data plotted for analysis are available in the supplementary data file.

---

**Supplementary Figure 1.**
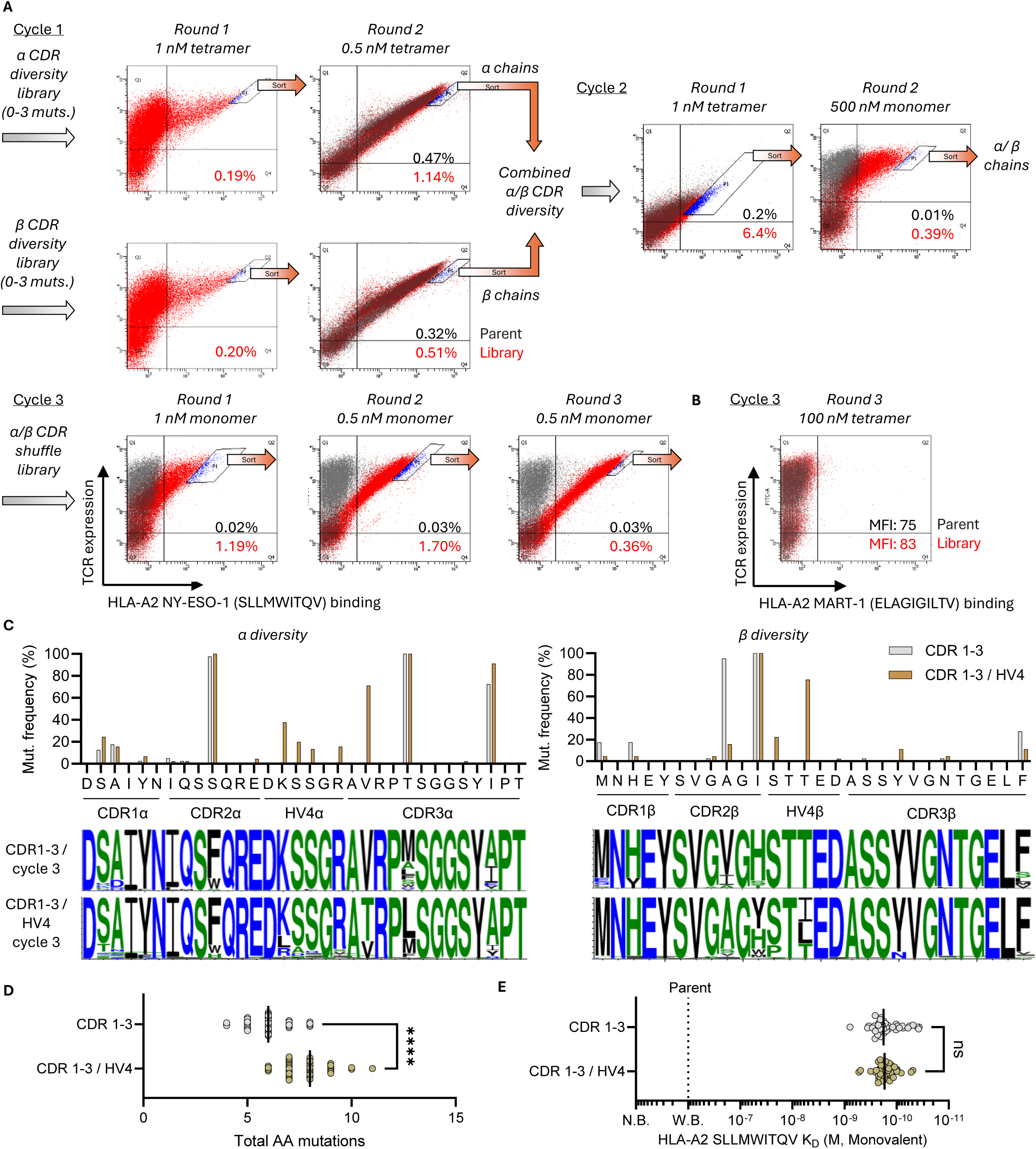
Selection and comparison of 1G4 TCR affinity maturation libraries. A) Example flow cytometry plots for enrichment of high-affinity TCR variants (red) across sequential cycles of CDR diversification and selection. Flow cytometry plots for parental 1G4 TCR (black) overlaid for comparison. Percentages represent the proportion of events within gated populations. B) Binding checks to an HLA-matched off-target peptide at the terminal round of cycle 3 selections to ensure peptide-dependent binding. C) Observed mutation frequencies at each alpha and beta CDR position in the terminal outputs of cycle 3 selections for libraries designed with either diversity encoded in CDRs 1-3 exclusively (CDR 1-3), or in combination with HV4 (CDR 1-3 / HV4), with associated sequence logos representing fractional representation of each amino acid. D-E) Comparison of total amino acid mutations (D), and monovalent affinities, as determined by Carterra kinetics (E), for unique outputs from the terminal round of cycle 3 selections for each CDR diversification strategy. Bars represent medians and statistical comparisons by two-sided Mann-Whitney tests. ****, p < 0.0001. n.s., not significant. N.B., Non-binder under assay conditions; W.B., Weak binder under assay conditions, unable to assign K_D_. MFI, mean fluorescence intensity.

**Supplementary Figure 2.**
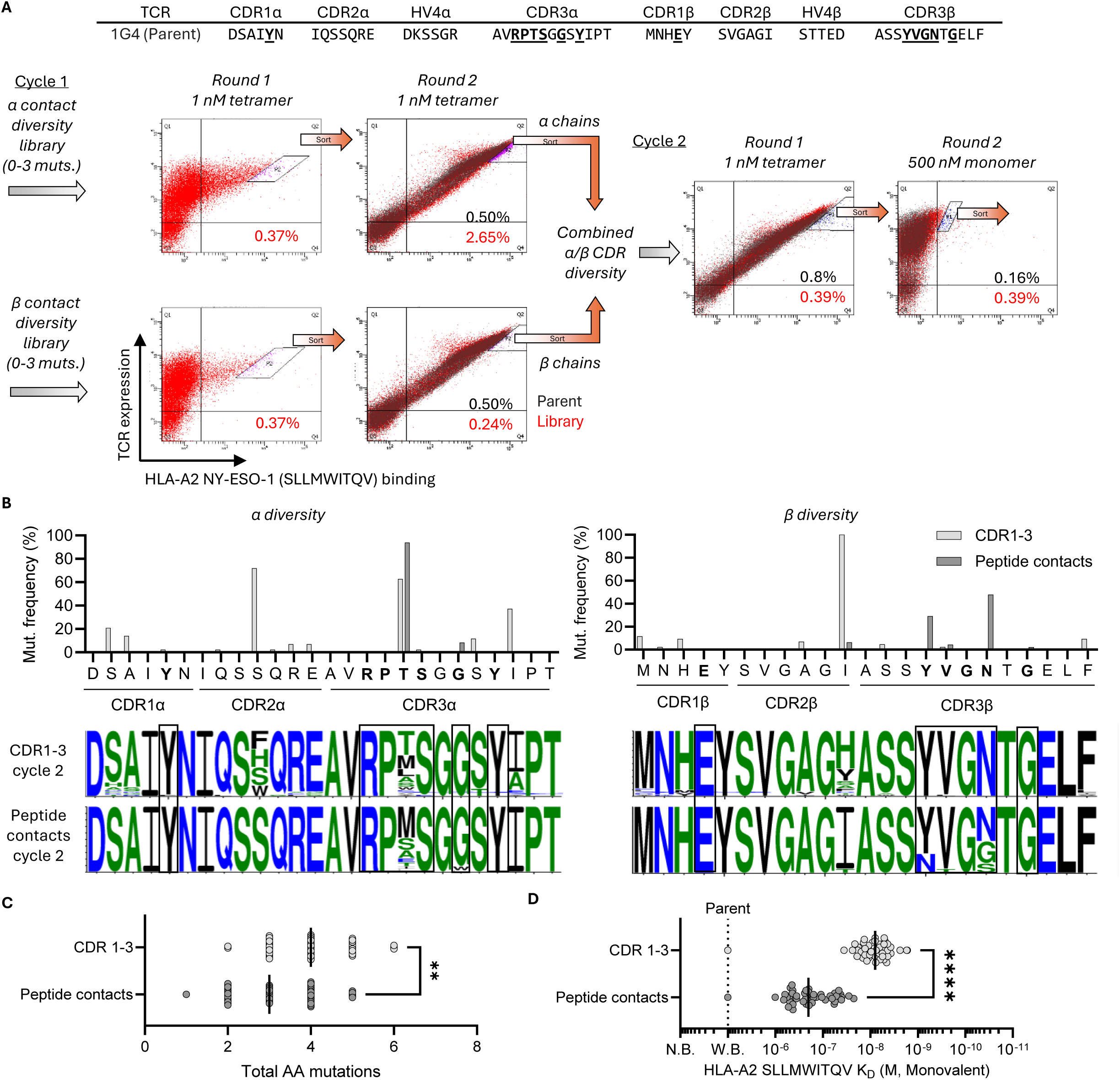
Selection and comparison of peptide-focused 1G4 TCR affinity maturation libraries. A) Sequence of 1G4 TCR with peptide-contacting sites denoted (bold underline) and example flow cytometry plots for enrichment of high-affinity 1G4 TCR variants (red) across sequential cycles of peptide contact diversification and selection. Flow cytometry plots for parental 1G4 TCR (black) overlaid for comparison. Percentages represent the proportion of events within gated populations. B) Observed mutation frequencies at each alpha and beta CDR position in the terminal outputs of cycle 2 selections for libraries designed with either diversity encoded in the entirety of CDRs 1-3, or only at peptide-contacting sites, with associated sequence logos representing fractional representation of each amino acid and peptide contacts denoted (bold, boxed). C-D) Comparison of total amino acid mutations (C) and monovalent affinities, as determined by Carterra kinetics (D), for unique outputs from the terminal round of cycle 2 selections for each diversification strategy. Bars represent medians and statistical comparisons by two-sided Mann-Whitney tests. ****, p < 0.0001; **, p < 0.01. N.B., Non-binder under assay conditions; W.B., Weak binder under assay conditions, unable to assign K_D_.

**Supplementary Figure 3.**
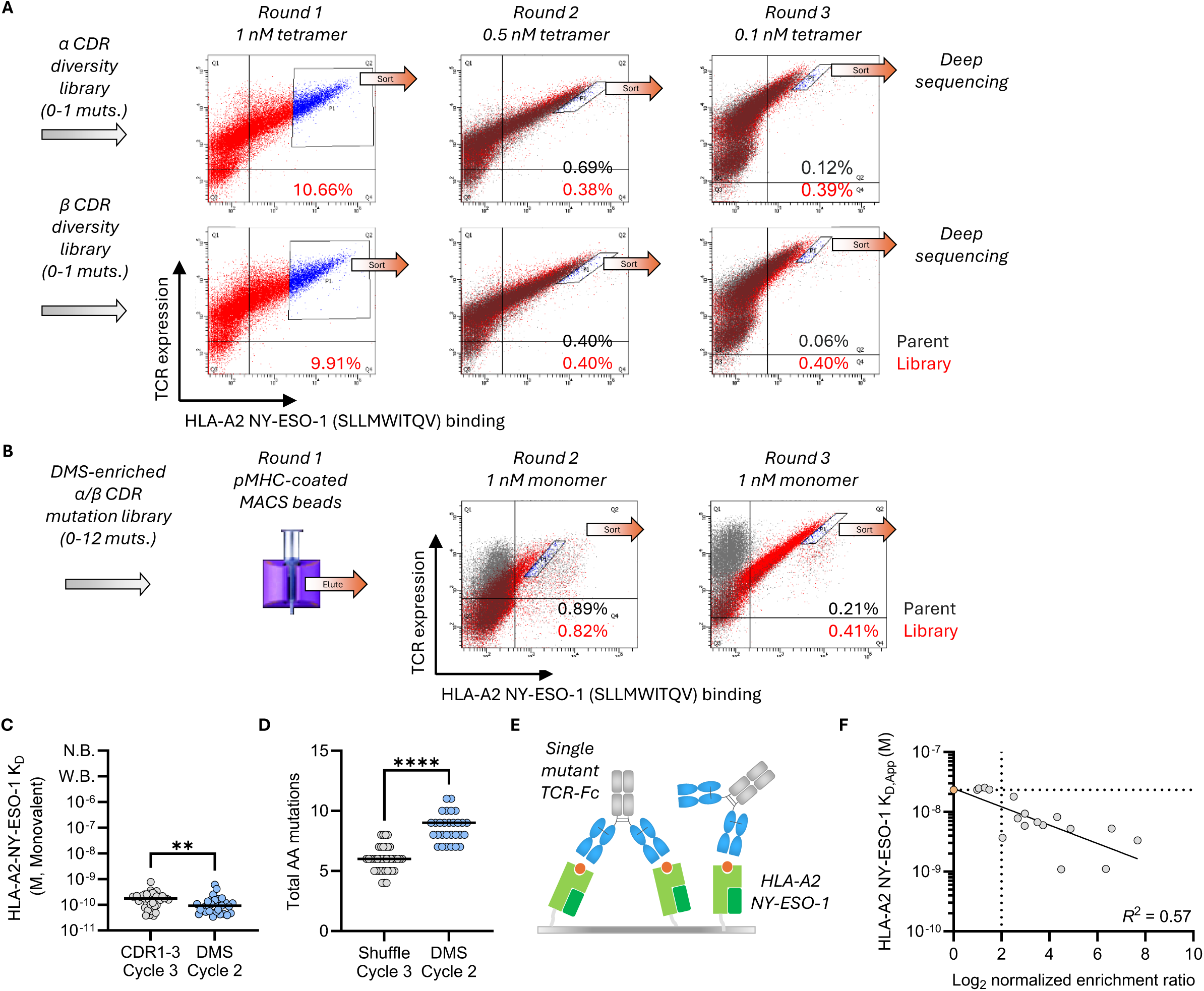
Design, selection, and characterization of 1G4 TCR DMS libraries. A-B) FACS-based enrichment of (A) singly substituted TCR variants (red) with improved binding over parental 1G4 TCR (black), pooled by diversified chain, or (B) high-affinity TCR variants containing designed combinations of DMS-enriched mutations (red). Percentages represent the proportion of events within gated populations. C-D) Comparisons of monovalent affinities, as assessed by Carterra kinetics (C), or total amino acid mutations (D) for unique outputs from the terminal selection round of affinity maturation for libraries designed either with iteratively enriched and re-shuffled random CDR1-3 mutations (CDR1-3 cycle 3) or enumerated combinations of DMS-enriched mutations (DMS cycle 2). Bars represent medians and statistical comparisons analyzed by two-sided Mann-Whitney tests. E) Schematic overview of avid Octet kinetics assays, with biotinylated pMHC immobilized on the streptavidin-coated sensor tip and TCR-Fc in solution. F) Correlation between apparent affinities and normalized enrichment ratios in the terminal round of selections for single substitution variants enriched in cycle 1 DMS libraries, as assessed by avid Octet kinetics and deep sequencing, respectively. *R*^2^, coefficient of determination for linear correlation. ****, p < 0.0001; **, p < 0.01. N.B., Non-binder under assay conditions; W.B., Weak-binder under assay conditions, unable to assign K_D_.

**Supplementary Figure 4.**
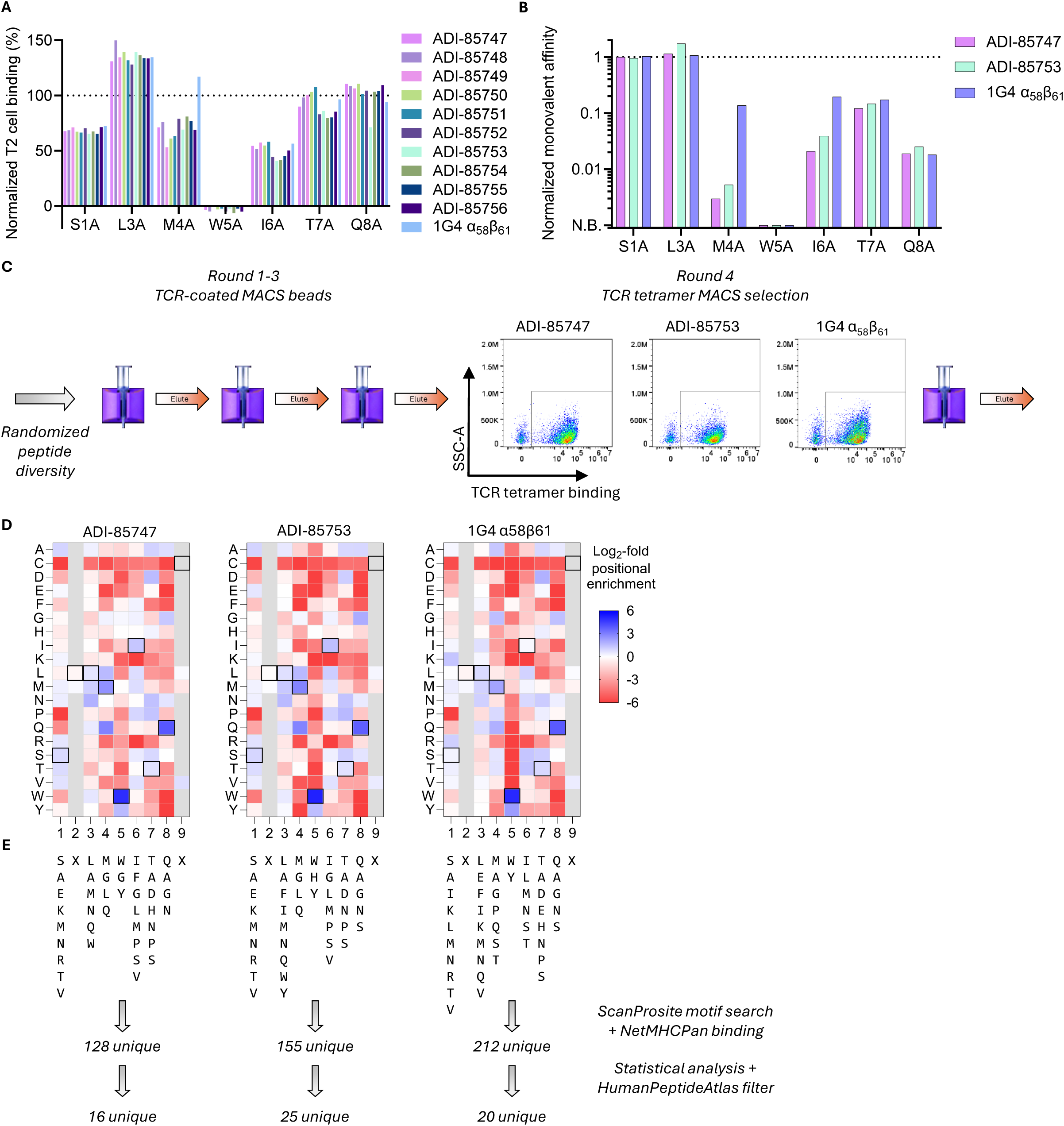
Specificity characterizations of high-affinity 1G4 TCR variants. A) Alanine scan assay for top 1G4 TCR variants expressed as TCR-Fc proteins binding avidly to T2 cells loaded with alanine-substituted variants of anchor-modified target peptide (SLLMWITQV), as assessed by flow cytometry and normalized to target peptide-loaded cells. B) Normalized monovalent affinities of high-affinity 1G4 TCR variants binding pMHC complexes loaded with alanine-substituted variants of anchor-modified target peptide, as assessed by Biacore kinetics and normalized to target pMHC complex. N.B., Non-binder under assay conditions. C) Sequential MACS-based enrichment of TCR-binding populations from yeast-display libraries encoding peptide-diversified pMHCs. D) Positional enrichment of each amino acid in the terminal round of selection of pMHC libraries with high-affinity 1G4 TCR variants relative to matched frequencies in the pre-selection library, as assessed by deep sequencing. Black outlines denote the amino acids of the anchor-modified target peptide. Gray boxes at anchor positions P2 and P9 denote amino acids not sampled in libraries to ensure peptide loading. E) Overview of computational pipeline to predict human off targets for each high-affinity TCR variant, depicting list of tolerated amino acids at each peptide position (log_2_ normalized enrichment ratio > 0), provided as criteria for ScanProSite motifs searches and down-selection. ‘X’ indicates all amino acids were searched at indicated position. Potential hits down-selected for predicted HLA-A2 binding, presence in human peptide datasets, and a statistically significant match to enriched motifs.

**Supplementary Figure 5.**
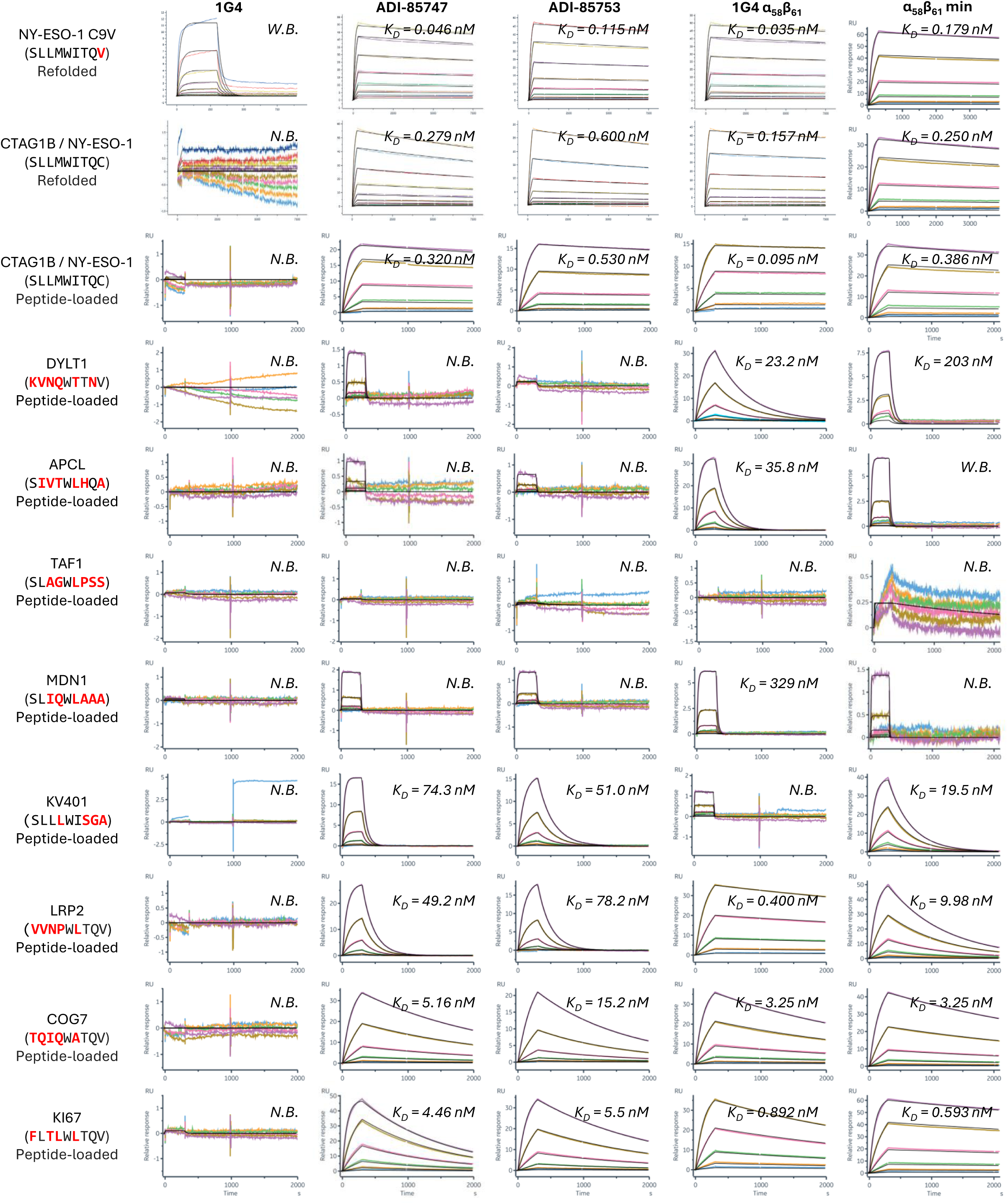
Binding to target and off-target pMHC complexes. Sensorgrams with associated K_D_ values for monovalent interactions between parental 1G4 TCR or high-affinity 1G4 TCR variants, and indicated target or off-target pMHC complexes, as assessed by Biacore kinetics. Monomeric pMHC complexes were generated either by refolding in the presence of peptide (refolded) or loading into peptide-receptive HLA proteins (peptide-loaded). Amino acid residues differing from the wild-type target peptide SLLMWITQC are highlighted in red. N.B., Non-binder under assay conditions; W.B., Weak binder under assay conditions, unable to assign K_D_.

**Supplementary Figure 6.**
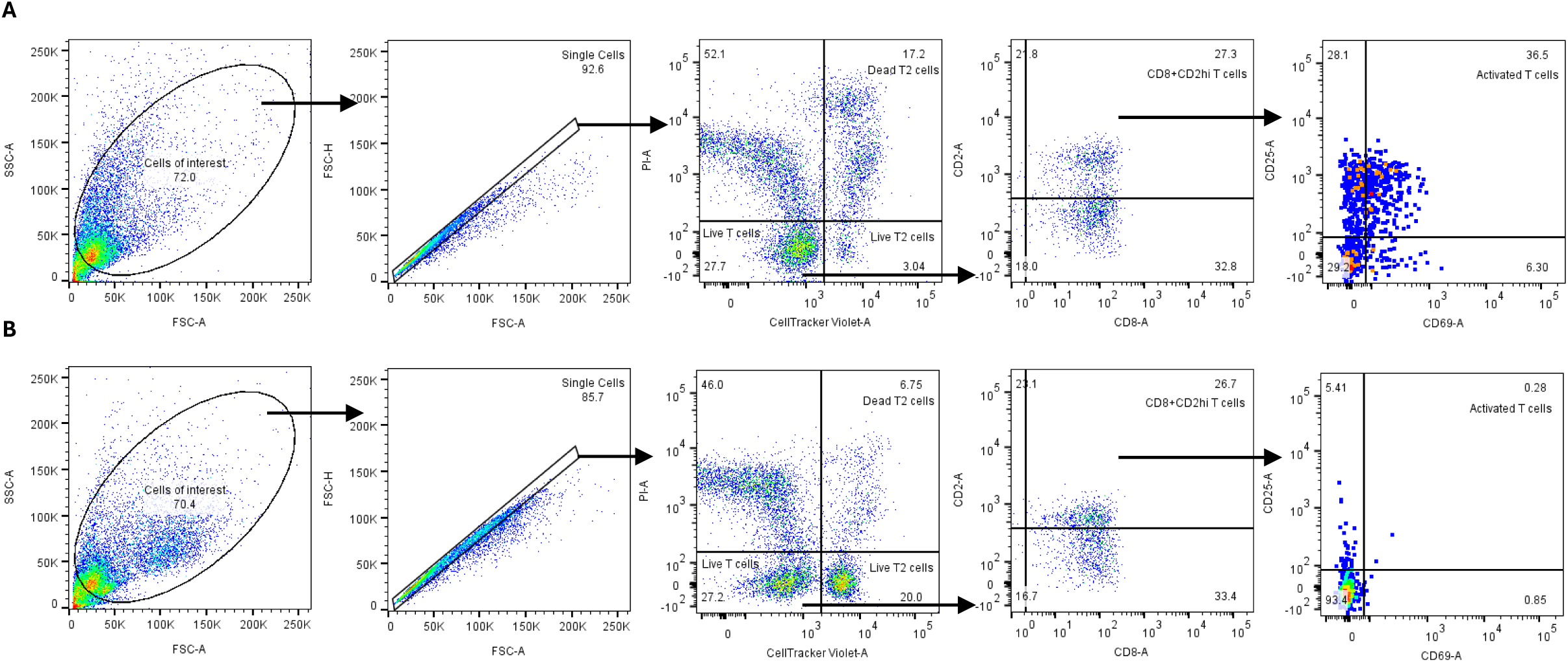
Representative flow cytometry analysis for bispecific T cell engager functional assays. A-B) Representative gating strategy showing doublet exclusion, delineation of live and dead target peptide-loaded T2 cells, defined as CellTracker^+^PI ^−^ and CellTracker^+^PI^+^ cells, respectively, and activated cytotoxic T cells, defined as CellTracker^−^PI^−^CD8^+^CD2^hi^CD25^+^CD69^+^ cells in either the presence (A) or absence (B) of bispecific T cell engager.

**Supplementary Table 1.** Sequences and monovalent binding properties of 1G4 TCR variants. Table of evaluated 1G4 TCR variants, indicating total amino acid mutations (muts.) relative to the parental 1G4 TCR, monovalent affinities (K_D_) and dissociation rate constants (k_off_) for binding to anchor-modified HLA-A2 NY-ESO-1 (SLLMWITQV), as assessed by Carterra kinetics, and the sequence of each alpha and beta chain CDR, highlighting mutations relative to parent (red). Library-derived variants are grouped by derivation, including affinity maturation libraries designed with iteratively shuffled single mutations within CDRs 1-3 exclusively (CDR1-3) or CDRs 1-3 and HV4 (CDR1-3 / HV4), or with enumerated combinations of DMS-enriched CDR mutations (DMS). Variants of the high-affinity control variant 1G4 α_58_β_61_ partially reverted to its parental sequence are also shown. W.B., Weak binder under assay conditions, unable to assign K_D_; N.D., Not determined due to weak binding; *, k_off_ threshold exceeded with < 5% dissociation observed during dissociation window, values may overestimate off-rate.

|  | **TCR** | **Muts.** | **K<sub>D</sub> (pM)** | **k<sub>off</sub> (s<sup>-1</sup>)** | **CDR1α** | **CDR2α** | **HV4α** | **CDR3α** | **CDR1β** | **CDR2β** | **HV4β** | **CDR3β** |
|---|---|---|---|---|---|---|---|---|---|---|---|---|
|  | 1G4 (Parent) | -- | W.B. | N.D. | DSAIYN | IQSSQRE | DKSSGR | AVRPTSGGSYIPT | MNHEY | SVGAGI | STTED | ASSYVGNTGELF |
| CDR1-3 | ADI-85747 | 8 | 36.9 | 2.1×10<sup>-5</sup> | D**K**AIYN | IQS**F**QRE | DKSSGR | AVRP**M**SGGSY**A**PT | MN**Y**EY | SVG**V**G**H** | STTED | ASSYVGNTGEL**S** |
|  | ADI-85748 | 6 | 39.8 | *1.4×10<sup>-5</sup> | DSAIYN | IQS**F**QRE | DKSSGR | AVRP**M**SGGSY**E**PT | MNHEY | SVG**V**G**H** | STTED | ASSYVGNTGEL**L** |
|  | ADI-85749 | 6 | 56.4 | 4.2×10<sup>-5</sup> | DSAIYN | IQS**W**QRE | DKSSGR | AVRP**M**SGGSY**A**PT | MN**Y**EY | SVG**V**G**H** | STTED | ASSYVGNTGELF |
|  | ADI-85750 | 7 | 48.4 | 2.1×10<sup>-5</sup> | DSAIYN | IQS**F**QRE | DKSSGR | AVRP**M**SGGSY**A**PT | **Q**NHEY | SVG**V**G**H** | STTED | ASSYVGNTGEL**L** |
|  | ADI-85751 | 6 | 37.8 | 2.5×10<sup>-5</sup> | DS**N**IYN | IQS**F**QRE | DKSSGR | AVRP**F**SGGSY**A**PT | MNHEY | SVG**I**G**S** | STTED | ASSYVGNTGELF |
| CDR1-3/ HV4 | ADI-85752 | 7 | 48.7 | 1.5×10<sup>-5</sup> | DSAI**F**N | IQS**H**QRE | DKSSGR | A**T**RP**L**SGGSY**A**PT | MNHEY | SVGAG**Y** | ST**I**ED | ASSYVGNTGELF |
|  | ADI-85753 | 9 | 52.7 | *1.4×10<sup>-5</sup> | DS**S**IYN | IQS**F**QRE | DKSSGR | A**T**RP**L**SGGSY**Q**PT | MNHEY | SV**SV**G**M** | **P**TTED | ASSYVGNTGELF |
|  | ADI-85754 | 7 | 81.3 | 3.6×10<sup>-5</sup> | DSAIYN | IQS**F**QRE | D**L**SSGR | A**T**RP**L**SGGSY**A**PT | MNHEY | SVGAG**Y** | ST**I**ED | ASSYVGNTGELF |
|  | ADI-85755 | 7 | 98.1 | 5.2×10<sup>-5</sup> | DSAIYN | IQS**F**QRE | D**R**SSGR | A**T**RP**L**SGGSY**A**PT | MNHEY | SVGAG**Y** | ST**I**ED | ASSYVGNTGELF |
|  | ADI-85756 | 6 | 99.5 | 4.9×10<sup>-5</sup> | D**T**AIYN | IQS**F**QRE | D**R**SSGR | AVRP**M**SGGSY**A**PT | MNHEY | SVGAG**Y** | ST**I**ED | ASSYVGNTGELF |
| DMS | ADI-111483 | 10 | 33.9 | *1.4×10<sup>-5</sup> | D**A**AIYN | IQS**F**Q**ES** | DKSSGR | AVRP**I**SGGSY**A**PT | MNHEY | SV**AI**G**H** | STTED | ASSYVGNTGEL**E** |
|  | ADI-111484 | 9 | 39.4 | 1.5×10<sup>-5</sup> | D**T**AIYN | IQS**F**Q**ES** | DKSSGR | AVRP**A**SGGSY**Y**PT | MNHEY | SV**AV**G**H** | STTED | ASSYVGNTGELF |
|  | ADI-111485 | 9 | 42.1 | *1.4×10<sup>-5</sup> | DSAIYN | IQS**F**Q**ES** | DKSSGR | AVRP**A**SGGSY**Q**PT | MN**F**EY | SVG**V**G**H** | STTED | ASSYVGNTGEL**S** |
|  | ADI-111486 | 9 | 43.2 | *1.4×10<sup>-5</sup> | DSAIYN | IQS**Y**Q**ES** | DKSSGR | AVRP**F**SGGSY**Q**PT | MN**F**EY | SV**AV**G**H** | STTED | ASSYVGNTGELF |
|  | ADI-111487 | 8 | 44.4 | 1.5×10<sup>-5</sup> | DSAIYN | IQS**F**QR**S** | DKSSGR | A**T**RP**A**SGGSYIPT | MNHEY | SV**AV**G**H** | STTED | ASSYVGNTGEL**S** |
| 1G4 α<sub>58</sub>β<sub>61</sub> variants | 1G4 α<sub>58</sub>β<sub>61</sub> | 14 | 19.6 | 1.4×10<sup>-5</sup> | DSAIYN | I**TPW**QRE | DKSSG**S** | AVRP**LLD**G**T**YIPT | MNHEY | SV**AIQT** | ST**I**ED | ASSY**L**GNTGELF |
|  | α<sub>58</sub>β<sub>61,rev</sub> | 5 | 274 | 1.1×10<sup>-4</sup> | DSAIYN | IQS**W**QRE | DKSSGR | AVRP**L**SGGSYIPT | MNHEY | SV**AI**G**T** | STTED | ASSYVGNTGELF |
|  | + Q57αT | 6 | 121 | 9.2×10<sup>-5</sup> | DSAIYN | I**T**S**W**QRE | DKSSGR | AVRP**L**SGGSYIPT | MNHEY | SV**AI**G**T** | STTED | ASSYVGNTGELF |
|  | + S58αP (α<sub>58</sub>β<sub>61,min</sub>) | 6 | 48.4 | 1.9×10<sup>-5</sup> | DSAIYN | IQ**P**WQRE | DKSSGR | AVRP**L**SGGSYIPT | MNHEY | SV**AI**G**T** | STTED | ASSYVGNTGELF |
|  | + R86αS | 6 | 240 | 1.0×10<sup>-4</sup> | DSAIYN | IQS**W**QRE | DKSSG**S** | AVRP**L**SGGSYIPT | MNHEY | SV**AI**G**T** | STTED | ASSYVGNTGELF |
|  | + S110αL | 6 | 188 | 5.6×10<sup>-5</sup> | DSAIYN | IQS**W**QRE | DKSSGR | AVRP**LL**GGSYIPT | MNHEY | SV**AI**G**T** | STTED | ASSYVGNTGELF |
|  | + G111αD | 6 | 107 | 4.4×10<sup>-5</sup> | DSAIYN | IQS**W**QRE | DKSSGR | AVRP**L**S**D**GSYIPT | MNHEY | SV**AI**G**T** | STTED | ASSYVGNTGELF |
|  | + S113αT | 6 | 144 | 5.5×10<sup>-5</sup> | DSAIYN | IQS**W**QRE | DKSSGR | AVRP**L**SGG**T**YIPT | MNHEY | SV**AI**G**T** | STTED | ASSYVGNTGELF |
|  | + G64βQ | 6 | 266 | 1.2×10<sup>-4</sup> | DSAIYN | IQS**W**QRE | DKSSGR | AVRP**L**SGGSYIPT | MNHEY | SV**AIQT** | STTED | ASSYVGNTGELF |
|  | + T84βI | 6 | 791 | 3.1×10<sup>-4</sup> | DSAIYN | IQS**W**QRE | DKSSGR | AVRP**L**SGGSYIPT | MNHEY | SV**AI**G**T** | ST**I**ED | ASSYVGNTGELF |
|  | + V109βL | 6 | 788 | 3.8×10<sup>-4</sup> | DSAIYN | IQS**W**QRE | DKSSGR | AVRP**L**SGGSYIPT | MNHEY | SV**AI**G**T** | STTED | ASSY**L**GNTGELF |

**Supplementary Table 2.** Sequences and avid binding properties of DMS-enriched 1G4 TCR variants. Table of 1G4 TCR variants bearing DMS-enriched single substitutions, with calculated enrichment ratios (ER) for each amino acid substitution in the terminal round of selections of 1G4 TCR DMS libraries, as determined by deep sequencing and normalized to the enrichment of the unmutated (parental) construct, calculated apparent equilibrium dissociation constants (K_D,App_) for binding to anchor-modified HLA-A2 NY-ESO-1 (SLLMWITQV), as determined by Octet kinetics in an avid orientation, and the sequence of each alpha and beta chain CDR, highlighting mutations relative to parent (red).

| **TCR** | **Norm. ER** | **K<sub>D,App</sub> (nM)** | **CDR1α** | **CDR2α** | **CDR3α** | **CDR1β** | **CDR2β** | **CDR3β** |
|---|---|---|---|---|---|---|---|---|
| 1G4 (Parent) | 1.00 | 23.2 | DSAIYN | IQSSQRE | AVRPTSGGSYIPT | MNHEY | SVGAGI | ASSYVGNTGELF |
| 1G4 S28αA | 1.98 | 23.2 | D**A**AIYN | IQSSQRE | AVRPTSGGSYIPT | MNHEY | SVGAGI | ASSYVGNTGELF |
| 1G4 S59αF | 96.3 | 5.24 | DSAIYN | IQS**F**QRE | AVRPTSGGSYIPT | MNHEY | SVGAGI | ASSYVGNTGELF |
| 1G4 R64αE | 2.22 | 24.6 | DSAIYN | IQSSQ**E**E | AVRPTSGGSYIPT | MNHEY | SVGAGI | ASSYVGNTGELF |
| 1G4 E65αS | 5.70 | 17.9 | DSAIYN | IQSSQR**S** | AVRPTSGGSYIPT | MNHEY | SVGAGI | ASSYVGNTGELF |
| 1G4 V106αT | 20.0 | 8.18 | DSAIYN | IQSSQRE | A**T**RPTSGGSYIPT | MNHEY | SVGAGI | ASSYVGNTGELF |
| 1G4 T109αY | 7.84 | 9.29 | DSAIYN | IQSSQRE | AVRP**Y**SGGSYIPT | MNHEY | SVGAGI | ASSYVGNTGELF |
| 1G4 T109αA | 6.38 | 7.72 | DSAIYN | IQSSQRE | AVRP**A**SGGSYIPT | MNHEY | SVGAGI | ASSYVGNTGELF |
| 1G4 I115αY | 29.4 | 5.21 | DSAIYN | IQSSQRE | AVRPTSGGSY**Y**PT | MNHEY | SVGAGI | ASSYVGNTGELF |
| 1G4 I115αA | 13.3 | 5.97 | DSAIYN | IQSSQRE | AVRPTSGGSY**A**PT | MNHEY | SVGAGI | ASSYVGNTGELF |
| 1G4 T117αV | 2.47 | 25.3 | DSAIYN | IQSSQRE | AVRPTSGGSYIP**V** | MNHEY | SVGAGI | ASSYVGNTGELF |
| 1G4 H29βF | 11.3 | 6.72 | DSAIYN | IQSSQRE | AVRPTSGGSYIPT | MN**F**EY | SVGAGI | ASSYVGNTGELF |
| 1G4 G58βA | 4.12 | 3.66 | DSAIYN | IQSSQRE | AVRPTSGGSYIPT | MNHEY | SV**A**AGI | ASSYVGNTGELF |
| 1G4 A63βI | 81.6 | 1.11 | DSAIYN | IQSSQRE | AVRPTSGGSYIPT | MNHEY | SVG**I**GI | ASSYVGNTGELF |
| 1G4 A63βV | 7.82 | 5.81 | DSAIYN | IQSSQRE | AVRPTSGGSYIPT | MNHEY | SVG**V**GI | ASSYVGNTGELF |
| 1G4 I65βD | 204 | 3.33 | DSAIYN | IQSSQRE | AVRPTSGGSYIPT | MNHEY | SVGAG**D** | ASSYVGNTGELF |
| 1G4 I65βH | 22.4 | 1.09 | DSAIYN | IQSSQRE | AVRPTSGGSYIPT | MNHEY | SVGAG**H** | ASSYVGNTGELF |
| 1G4 F117βE | 2.81 | 23.5 | DSAIYN | IQSSQRE | AVRPTSGGSYIPT | MNHEY | SVGAGI | ASSYVGNTGEL**E** |

## References

1. Klebanoff CA, Chandran SS, Baker BM, Quezada SA, Ribas A. T cell receptor therapeutics: immunological targeting of the intracellular cancer proteome. Nat Rev Drug Discov 22, 996–1017 (2023).

2. Hassel JC, et al. Three-Year Overall Survival with Tebentafusp in Metastatic Uveal Melanoma. N Engl J Med 389, 2256–2266 (2023).

3. Dolgin E. First soluble TCR therapy opens ’new universe’ of cancer targets. Nat Biotechnol 40, 441–444 (2022).

4. Liddy N, et al. Monoclonal TCR-redirected tumor cell killing. Nat Med 18, 980–987 (2012).

5. Robinson RA, McMurran C, McCully ML, Cole DK. Engineering soluble T-cell receptors for therapy. FEBS J 288, 6159–6173 (2021).

6. Bi J, Jiang L, Zhao J, Zhuang X, Pan L. Targeting peptide-HLA complexes for precision immunotherapy. Trends Pharmacol Sci 47, 603–621 (2026).

7. Gerber HP, Presta LG. TCR mimic compounds for pHLA targeting with high potency modalities in oncology. Front Oncol 12, 1027548 (2022).

8. Stone JD, Kranz DM. Role of T cell receptor affinity in the efficacy and specificity of adoptive T cell therapies. Front Immunol 4, 244 (2013).

9. Zhao Y, et al. High-affinity TCRs generated by phage display provide CD4+ T cells with the ability to recognize and kill tumor cell lines. J Immunol 179, 5845–5854 (2007).

10. Cameron BJ, et al. Identification of a Titin-derived HLA-A1-presented peptide as a cross-reactive target for engineered MAGE A3-directed T cells. Sci Transl Med 5, 197ra103 (2013).

11. Linette GP, et al. Cardiovascular toxicity and titin cross-reactivity of affinity-enhanced T cells in myeloma and melanoma. Blood 122, 863–871 (2013).

12. Raman MC, et al. Direct molecular mimicry enables off-target cardiovascular toxicity by an enhanced affinity TCR designed for cancer immunotherapy. Sci Rep 6, 18851 (2016).

13. Holland CJ, et al. Specificity of bispecific T cell receptors and antibodies targeting peptide-HLA. J Clin Invest 130, 2673–2688 (2020).

14. Lowe KL, Cole D, Kenefeck R, I OK, Lepore M, Jakobsen BK. Novel TCR-based biologics: mobilising T cells to warm ’cold’ tumours. Cancer Treat Rev 77, 35–43 (2019).

15. Du H, et al. Targeting peptide antigens using a multiallelic MHC I-binding system. Nat Biotechnol 43, 1683–1693 (2025).

16. Yang X, et al. Facile repurposing of peptide-MHC-restricted antibodies for cancer immunotherapy. Nat Biotechnol 41, 932–943 (2023).

17. Aggen DH, Chervin AS, Insaidoo FK, Piepenbrink KH, Baker BM, Kranz DM. Identification and engineering of human variable regions that allow expression of stable single-chain T cell receptors. Protein Eng Des Sel 24, 361–372 (2011).

18. Li Y, et al. Directed evolution of human T-cell receptors with picomolar affinities by phage display. Nat Biotechnol 23, 349–354 (2005).

19. Wagner EK, Qerqez AN, Stevens CA, Nguyen AW, Delidakis G, Maynard JA. Human cytomegalovirus-specific T-cell receptor engineered for high affinity and soluble expression using mammalian cell display. J Biol Chem 294, 5790–5804 (2019).

20. Smith SN, Harris DT, Kranz DM. T Cell Receptor Engineering and Analysis Using the Yeast Display Platform. Methods Mol Biol 1319, 95–141 (2015).

21. Lopatnikova JA, Sennikov SV. Bispecific immunotherapy based on antibodies, T-cell receptors, and aptamers: mechanisms of action, adverse effects, and future perspectives. Front Immunol 16, 1679092 (2025).

22. Chen JL, et al. Identification of NY-ESO-1 peptide analogues capable of improved stimulation of tumor-reactive CTL. J Immunol 165, 948–955 (2000).

23. McCormack E, et al. Bi-specific TCR-anti CD3 redirected T-cell targeting of NY-ESO-1- and LAGE-1-positive tumors. Cancer Immunol Immunother 62, 773–785 (2013).

24. Sami M, et al. Crystal structures of high affinity human T-cell receptors bound to peptide major histocompatibility complex reveal native diagonal binding geometry. Protein Eng Des Sel 20, 397–403 (2007).

25. Rappazzo CG, et al. Broad and potent activity against SARS-like viruses by an engineered human monoclonal antibody. Science 371, 823–829 (2021).

26. Boulter JM, et al. Stable, soluble T-cell receptor molecules for crystallization and therapeutics. Protein Eng 16, 707–711 (2003).

27. Chen JL, et al. Structural and kinetic basis for heightened immunogenicity of T cell vaccines. J Exp Med 201, 1243–1255 (2005).

28. Zupancic JM, et al. Directed evolution of potent neutralizing nanobodies against SARS-CoV-2 using CDR-swapping mutagenesis. Cell Chem Biol 28, 1379–1388 e1377 (2021).

29. Aleksic M, et al. Dependence of T cell antigen recognition on T cell receptor-peptide MHC confinement time. Immunity 32, 163–174 (2010).

30. Purbhoo MA, et al. Quantifying and imaging NY-ESO-1/LAGE-1-derived epitopes on tumor cells using high affinity T cell receptors. J Immunol 176, 7308–7316 (2006).

31. Robertson IB, et al. Tuning the potency and selectivity of ImmTAC molecules by affinity modulation. Clin Exp Immunol 215, 105–119 (2024).

32. Jores R, Alzari PM, Meo T. Resolution of hypervariable regions in T-cell receptor beta chains by a modified Wu-Kabat index of amino acid diversity. Proc Natl Acad Sci U S A 87, 9138–9142 (1990).

33. Riley TP, Baker BM. The intersection of affinity and specificity in the development and optimization of T cell receptor based therapeutics. Semin Cell Dev Biol 84, 30–41 (2018).

34. Crean RM, et al. Molecular Rules Underpinning Enhanced Affinity Binding of Human T Cell Receptors Engineered for Immunotherapy. Mol Ther Oncolytics 18, 443–456 (2020).

35. Yin R, Ribeiro-Filho HV, Lin V, Gowthaman R, Cheung M, Pierce BG. TCRmodel2: high-resolution modeling of T cell receptor recognition using deep learning. Nucleic Acids Res 51, W569–W576 (2023).

36. Dunn SM, et al. Directed evolution of human T cell receptor CDR2 residues by phage display dramatically enhances affinity for cognate peptide-MHC without increasing apparent cross-reactivity. Protein Sci 15, 710–721 (2006).

37. Sharma P, Kranz DM. Subtle changes at the variable domain interface of the T-cell receptor can strongly increase affinity. J Biol Chem 293, 1820–1834 (2018).

38. Zhang H, et al. Identification of NY-ESO-1(157-165) Specific Murine T Cell Receptors With Distinct Recognition Pattern for Tumor Immunotherapy. Front Immunol 12, 644520 (2021).

39. Birnbaum ME, et al. Deconstructing the peptide-MHC specificity of T cell recognition. Cell 157, 1073–1087 (2014).

40. Gee MH, et al. Antigen Identification for Orphan T Cell Receptors Expressed on Tumor-Infiltrating Lymphocytes. Cell 172, 549–563 e516 (2018).

41. Foldvari Z, et al. A systematic safety pipeline for selection of T-cell receptors to enter clinical use. NPJ Vaccines 8, 126 (2023).

42. Jones HF, Aretz ZEH, Gejman RS, Cicic T, Scheinberg DA. CD8 co-receptor modulates the specificity profile of the 1G4 TCR against NY-ESO-1. Mol Ther 34, 479–493 (2026).

43. Harris DT, et al. Deep Mutational Scans as a Guide to Engineering High Affinity T Cell Receptor Interactions with Peptide-bound Major Histocompatibility Complex. J Biol Chem 291, 24566–24578 (2016).

44. Stadinski BD, et al. Effect of CDR3 sequences and distal V gene residues in regulating TCR-MHC contacts and ligand specificity. J Immunol 192, 6071–6082 (2014).

45. Hellman LM, et al. Improving T Cell Receptor On-Target Specificity via Structure-Guided Design. Mol Ther 27, 300–313 (2019).

46. Pierce BG, et al. Computational design of the affinity and specificity of a therapeutic T cell receptor. PLoS Comput Biol 10, e1003478 (2014).

47. Cole DK, et al. T-cell receptor (TCR)-peptide specificity overrides affinity-enhancing TCR-major histocompatibility complex interactions. J Biol Chem 289, 628–638 (2014).

48. Karapetyan AR, et al. TCR Fingerprinting and Off-Target Peptide Identification. Front Immunol 10, 2501 (2019).

49. Mason D. A very high level of crossreactivity is an essential feature of the T-cell receptor. Immunol Today 19, 395–404 (1998).

50. Sewell AK. Why must T cells be cross-reactive? Nat Rev Immunol 12, 669–677 (2012).

51. Wooldridge L, et al. A single autoimmune T cell receptor recognizes more than a million different peptides. J Biol Chem 287, 1168–1177 (2012).

52. Hong K-L, et al. Predicting TCR antigen specificity at proteome-scale with synthetic immune cells and machine learning. bioRxiv, 2025.2007.2023.666264 (2025).

53. Poole A, et al. Therapeutic high affinity T cell receptor targeting a KRAS(G12D) cancer neoantigen. Nat Commun 13, 5333 (2022).

54. Birnbaum ME, Dong S, Garcia KC. Diversity-oriented approaches for interrogating T-cell receptor repertoire, ligand recognition, and function. Immunol Rev 250, 82–101 (2012).

55. Riley TP, et al. A generalized framework for computational design and mutational scanning of T-cell receptor binding interfaces. Protein Eng Des Sel 29, 595–606 (2016).

56. Gietz RD. Yeast transformation by the LiAc/SS carrier DNA/PEG method. Methods Mol Biol 1163, 33–44 (2014).

57. Brown ME, et al. Assessing the binding properties of the anti-PD-1 antibody landscape using label-free biosensors. PLoS One 15, e0229206 (2020).

58. Holec PV, Breuckman KC, Leddy O, White FM, Bryson BD, Birnbaum ME. High-throughput screening for class I peptide MHC binding via yeast surface display. Proc Natl Acad Sci U S A 122, e2514741122 (2025).

59. Holec PV, Camacho KV, Breuckman KC, Mou J, Birnbaum ME. Proteome-Scale Screening to Identify High-Expression Signal Peptides with Minimal N-Terminus Biases via Yeast Display. ACS Synth Biol 11, 2405–2416 (2022).

60. Magoc T, Salzberg SL. FLASH: fast length adjustment of short reads to improve genome assemblies. Bioinformatics 27, 2957–2963 (2011).

61. Sigrist CJA, Cuche BA, de Castro E, Coudert E, Redaschi N, Bridge A. The PROSITE database for protein families, domains, and sites. Nucleic Acids Res 54, D451–D458 (2026).

62. Reynisson B, Alvarez B, Paul S, Peters B, Nielsen M. NetMHCpan-4.1 and NetMHCIIpan-4.0: improved predictions of MHC antigen presentation by concurrent motif deconvolution and integration of MS MHC eluted ligand data. Nucleic Acids Res 48, W449–W454 (2020).

63. Deutsch EW, et al. Human Plasma PeptideAtlas. Proteomics 5, 3497–3500 (2005).

64. Liu CY, et al. Structure-based engineering of a novel CD3epsilon-targeting antibody for reduced polyreactivity. MAbs 15, 2189974 (2023).

